# Expanding the ACE-tRNA repertoire across all amino acids and stop codons enables precision and platform therapeutic nonsense suppression

**DOI:** 10.64898/2026.12.09.772612

**Authors:** Kari Thrasher, Zachary Cheung, Jeffrey T. Gabell, Sacha Spelier, John D. Lueck, Joseph J. Porter

## Abstract

Nonsense mutations resulting in premature termination codons represent a common mechanism leading to >7,000 genetic diseases, collectively affecting millions of people worldwide. Nonsense suppressor or Anticodon-Edited tRNAs (ACE-tRNAs) have emerged as a therapeutic approach to alleviate nonsense-associated genetic diseases. Here we screen all 246 unique high-confidence human tRNAs function at suppressing all 3 premature termination codons. Nonsense suppression efficiency across all ACE-tRNAs spans 3 orders of magnitude, tracking in part with tRNA identity-element usage. The current repertoire of ACE-tRNAs is now well suited for a precision therapeutic approach with conversion of a PTC to the original amino acid encoded. The screen has also confirmed that leucine and serine ACE-tRNAs are particularly well suited for a platform approach with a wide range of PTCs instead converted to Leu or Ser. Here we demonstrate that ACE-tRNAs can be used for both precision and platform rescue of common PTCs that cause both cystic fibrosis and choroideremia. We also found that ACE-tRNA hits will likely function across a wide range of tissues as ACE-tRNAs displayed high efficiency nonsense suppression efficiency across 5 cell lines.

**GRAPHICAL ABSTRACT:** 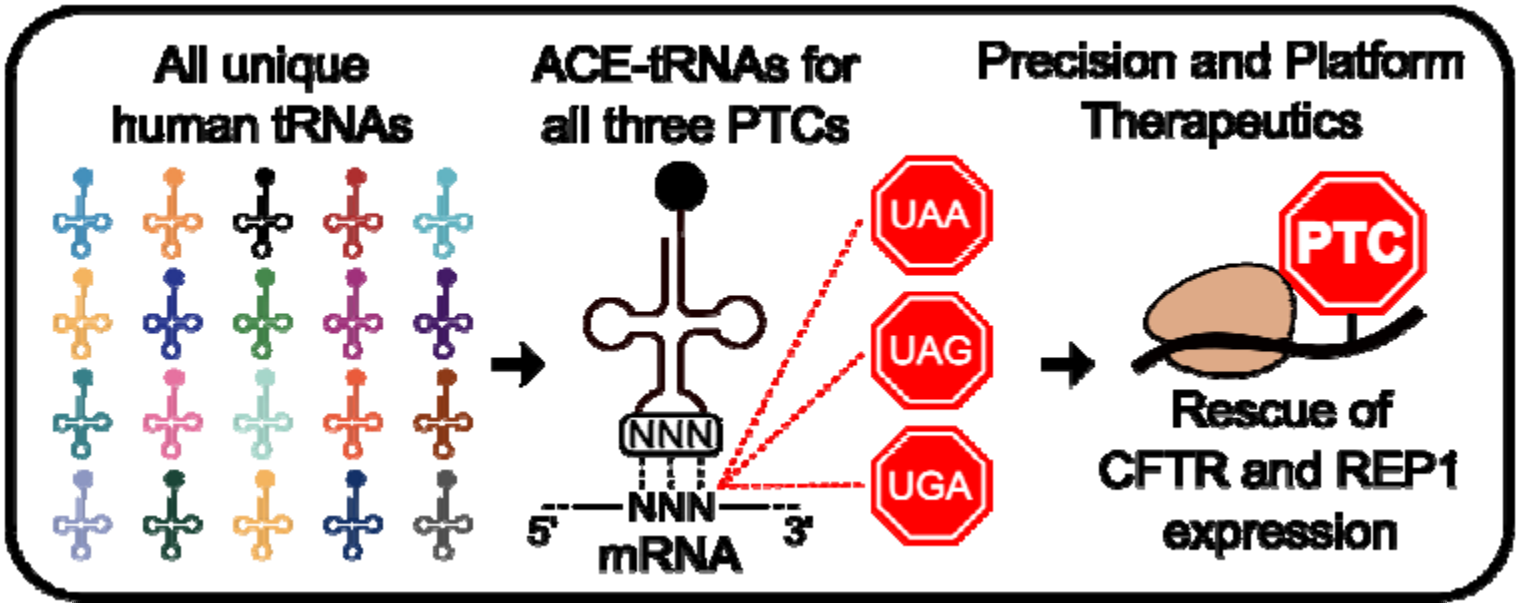

## INTRODUCTION

More than 7000 genetic diseases have been characterized, affecting collectively hundreds of millions of humans worldwide. Up to 24% of people in this group harbor a nonsense mutation in the affected gene (1). Nonsense mutations are caused by single nucleotide substitutions, which convert a codon originally encoding an amino acid to one of three stop codons (UAA, UAG, UGA). These premature stop codons (PTCs) result in production of truncated, often non-functional, proteins. Further, the cellular surveillance mechanism, nonsense mediated decay, leads to degradation of the PTC-containing mRNA transcripts (2).

Nonsense mutations lead to a range of genetic diseases, some of which include cystic fibrosis (3–8), mucopolysaccharidosis type I (9–11), Alport syndrome (12,13), B-thalassemia (14,15), choroideremia (16), Duchenne muscular dystrophy (17,18), xeroderma pigmentosum (19), hereditary diffuse gastric cancer (20), breast cancer (21), CDKL5 deficiency disorder (22), long QT syndrome (23), frontotemporal dementia (24), and Rett syndrome (25). Due to the common molecular mechanism of genetic disease caused by nonsense mutations, premature translation termination, a variety of methods to rescue protein expression from PTCs have been investigated. These therapeutic approaches include gene editing, such as CRISPR/Cas approaches, to repair the underlying genetic defect (26), small molecule translational readthrough inducing drugs (TRIDs) (27), antisense oligonucleotides (ASOs) (28), and nonsense suppressor tRNAs (sup-tRNAs) also known as anticodon-edited tRNAs (ACE-tRNAs) (29–31).

The anticodon of an ACE-tRNA is changed such that it is now cognate to a stop codon, while maintaining the sequences composing the body of the tRNA (Fig. S1A). This means that while the ACE-tRNA is still charged by its cognate aminoacyl-tRNA synthetase (aaRS), it will now suppress a PTC in the ribosomal A-site due to the altered anticodon. Mammalian genomes contain many ‘isodecoder’ tRNA genes, tRNAs with differing body sequences, but which contain the same anticodon sequence (32). Further, most amino acids are encoded for by multiple codons, with the ‘isoacceptor’ tRNA genes corresponding to all tRNAs that are charged with a particular amino acid regardless of anticodon sequence. Here, our approach was to screen all 246 unique high-confidence human tRNAs for their efficiency at suppressing UAA, UAG, an UGA stop codons, with the goal of producing ACE-tRNAs for all three stops for each isoacceptor family (i.e. each amino acid) (32,33). Our previous screen was restricted to 19 of the 60 possible ACE-tRNA families as we screened those ACE-tRNAs that corresponded to PTCs that could result from a single nucleotide substitution (3), while here we screened all 60 ACE-tRNA families. To carry this out, we extended our previously described cloning and screening approach to determine the PTC suppression efficiency for all unique ACE-tRNA sequences (3,33).

With top performing ACE-tRNAs in hand we tested the capability of these ACE-tRNAs to rescue PTCs in cystic fibrosis transmembrane conductance regulator (CFTR) and REP1, with the loss of these proteins causing cystic fibrosis and choroideremia, respectively. ACE-tRNAs identified in the screen displaying high efficiency were able to rescue near-WT levels of these proteins when expressed from cDNA.

As ACE-tRNA^Leu^ and ACE-tRNA^Ser^ displayed high efficiency suppression of all three stop codons, they have emerged as top candidates for platform therapeutics. A platform therapeutic in the context of ACE-tRNAs means that one or a small handful of ACE-tRNAs can be applied to the treatment of many PTC sites across many genes for the treatment of many genetic diseases (6). As genetic disease can affect any human tissue, we screened all ACE-tRNA^Leu^_UGA_ and ACE-tRNA^Ser^_UGA_ suppressors across 5 cells lines to determine if a top candidate could be predicted to perform equally well across tissue types. Further, our previous work has identified optimized ACE-tRNAs (33), with similar questions about cell type specificity, we wanted to determine if the optimized sequences always outperform the original sequences across these 5 cell lines. Ultimately, for the cell lines tested, high performing ACE-tRNAs always performed well, with optimized ACE-tRNA sequences always meeting or exceeding the performance of the unoptimized parent ACE-tRNA sequence. This indicates that while there may be some differences in terms of peak function of an ACE-tRNA across cell types, an ACE-tRNA with the highest PTC suppression activity within a family identified in this study will likely display the highest function for that isoacceptor family regardless of cell type.

Here we report the results of a screen of all unique human ACE-tRNAs, which both expands the repertoire of available ACE-tRNAs for both precision therapeutics and confirms ACE-tRNA^Leu^ and ACE-tRNA^Ser^ as the leading candidates for platform ACE-tRNA therapeutics.

## METHODS

### Cloning and screening of ACE-tRNA UAA, UAG, and UGA suppressor libraries

Duplexed complimentary DNA oligonucleotides comprising the sequence of each ACE-tRNA were ordered from Integrated DNA Technologies (IDT), diluted to 100 ng/μL in 1x IDT Duplex Buffer (30 mM HEPES, pH 7.5; 100 mM potassium acetate), annealed by heating to 95 °C in a thermocycler followed by cooling to 4 °C over 30 minutes, and diluted to 10 ng/μL in molecular biology grade H_2_O. Golden Gate reactions were composed of 4.5 μL molecular biology grade H_2_O, 1 μL 10x Cutsmart Buffer (NEB), 1 μL ATP (10 mM ATP stock), 1 μL T4 DNA ligase (400 U/μL, NEB), 0.5 μL BbsI-HF (20 U/μL, NEB), 1 μL annealed ACE-tRNA oligonucleotides (10 ng/μL), and 1 μL pNanoRePorter 2.0 vector (33) (50 ng/μL vector stock; DNA sequence shown in “pDNA seqs” tab of the Supplemental Data). To transform the Golden Gate reactions, 1.5 μL of each reaction was added to 20 μL of NEB5α chemically competent *E. coli* (NEB) in a deep 96-well block (Enzyscreen), incubated at 42 °C for 45 sec, incubated on ice for 2 min, 75 μL of ZYM-505 media (34) was added to each well, the cells were then incubated at 37 °C shaking at 300 rpm for 1 hour, and 1.2 mL of ZYM-505 media containing ampicillin was added before the culture blocks were replaced in the incubator overnight (37 °C, 300 rpm). Plasmid DNA was isolated using the NucleoBond 96 Xtra EF miniprep kit according to manufacturer instructions (Macherey-Nagel). The DNA concentration was determined using a Take3 Trio plate and Synergy LX microplate reader (BioTek) and normalized to 50 ng/μL. The ACE-tRNA screen DNA was mixed at equal volume with pUC57 mini (150 ng/μL), which was prepared using a NucleoBond PC 10000 EF, Giga kit (Macherey-Nagel). The DNA was transfected into HEK293T cells using Lipofectamine 2000 and after 24 hours the dual luciferase assay (Promega) was performed as described previously (33). The normalized suppression efficiency for each ACE-tRNA was calculated according to the equation (((Nluc-PTC + ACE-tRNA)/Fluc)/amino acid normalization factor)/((Nluc-PTC + Scrambled control)/Fluc) (Fig. S1G).

### Cell culture

All cell lines in this study were obtained from ATCC except for 16HBEge G542X cells which were obtained from the Cystic Fibrosis Foundation Therapeutics Lab (35). HEK293T, HeLa, and HepG2 cells were cultured in DMEM (Gibco, 11965-092) supplemented with 10% fetal bovine serum (Gibco, 26140-079) and 1% penicillin/streptomycin/glutamine (Gibco, 10378-016). 16HBE14o- cells were cultured in minimum essential medium (MEM) (Gibco, 11095-080) supplemented with 10% fetal bovine serum (Gibco, 26140-079) and 1% penicillin/streptomycin/glutamine (Gibco, 10378-016). Fischer rat thyroid (FRT) cells were maintained in F-12 Ham (Sigma, F6636) supplemented with 10% fetal bovine serum (Gibco, 26140-079) and 1% penicillin/streptomycin (Gibco,15140-122).. All of the above cell lines were maintained at 37°C and 5% CO_2_. 16HBE14o- cells were grown on plates coated with coating solution [LHC-8 basal medium (Gibco, 12677-027), 1.34 µL/mL bovine serum albumin (BSA) 7.5% (Gibco, 15260-037), 10 µL/mL bovine collagen solution, type 1 (Advanced BioMatrix, 5005-100ML) and 10 µL/mL fibronectin from human plasma (Thermo Fisher Scientific, 33016-015)]. All cells were dissociated with TrypLE Express (Gibco, 12604-013) for subculturing.

### CFTR transfection and In-gel luminescence measurements

Plasmids for expression of CFTR WT and p.G542X with N-terminal Nluc tags were produced as previously described (6) and co-transfected along with plasmids expressing four copies of each ACE-tRNA and a plasmid expressing sfGFP as a transfection control (DNA sequence shown in “pDNA seqs” tab of the Supplemental Data) into HEK293T cells using Calfectin (SignaGen Laboratories). For transfection 2 mL of HEK293T cells at a concentration of 3 × 10^5^ cells/mL were plated in each well of a 6-well plate 24 hours before performing the transfection. At 30-60 minutes before the transfection, the media in each well was exchanged with 1 mL of fresh complete media. DNA for each condition was composed of a mix of CFTR plasmid (225 ng/μL), 4x tRNA plasmid (250 ng/μL), and sfGFP plasmid (25 ng/μL) at 2 μL per each DNA in the mix. For transfection, the DNA mix was suspended in 100 μL of serum-free media to which 3 μL of calfectin reagent was added. The DNA/calfectin mix was incubated for 12 minutes at RT, 100 μL was added dropwise to each well of cells, and the plates were placed in an incubator overnight at 37 °C/5% CO_2_. The following morning (∼16 hrs), the media in each well was replaced with 2 mL of fresh complete media. Cell lysate was harvested 24 hours after transfection. To carry this out, the media was aspirated, the cells were washed with 1 mL of DPBS, 100 μL of RIPA buffer (Pierce, Ref 89901) supplemented with protease inhibitor cocktail (MedChemExpress, Cat. #HY-K0011) was added to each well, the cell lysate was harvested with mechanical disruption by cell scraper, and lysate was homogenized by passing through a Qiashredder column (Qiagen). Total protein concentration was determined by BCA assay (Pierce), 50 μg of each sample was resolved on a 4-12% SDS-PAGE gel (Invitrogen), the Nluc in-gel-luminescence and sfGFP in-gel-fluorescence was imaged, and CFTR C-band (mature, fully glycosylated form of CFTR) abundance was determined by densitometry using Image Lab (6.1.0) as previously described (33).

### Production of stable FRTs

CFTR variant stable lines were produced in the FRT parent cell line. PB transposon vector expressing CFTR variant and PB transposase (DNA sequence shown in “pDNA seqs” tab of the Supplemental Data) was transfected into FRT cells using Lipofectamine LTX and Plus reagent (Invitrogen by Thermo Fisher Scientific, 15338-100) according to manufacturer’s guidelines with slight modifications. Briefly, 500,000 cells were plated in each well of a 6-well plate on the day of transfection and incubated in a 37°C/5% CO_2_ incubator for 20-30 min. The transfection mixture was prepared by combining diluted DNA [3 µg DNA and 3 µL PLUS reagent in 150 µL Opti-MEM (Gibco, 51985-034)] and diluted Lipofectamine LTX reagent (9 µL Lipofectamine LTX reagent in 150 µL Opti-MEM), incubated for 5 min at room temperature, and then added to pre-plated cells. The media was changed to normal cell culture media 16-24 h post transfection and then to 0.5 µg/mL puromycin (InvivoGen, ant-pr-1) media 48 h post transfection to begin selection. Cells were maintained in puromycin media until complete cell death was observed in the negative control plate.

### Ussing measurements

FRT cells stably expressing CFTR variants were cultured as described above. 100,000 cells were seeded onto transwell inserts 96 h before assay. Where indicated, cells were treated with CFTR correctors 3 µM elexacaftor (E, VX-445, Selleck Chemicals, S8851) and 3 µM tezacaftor (T, VX-661, Selleck Chemicals, S7059) 24 h before assay. CFTR potentiator ivacaftor (I, VX-770, Selleck Chemicals, S1144) was added acutely while running the experiment. Transepithelilal electrical resistance was measured with EVOM^2^ (Epithelial Volt/Ohm meter) (World Precision Instruments, Sarasota, FL, USA) to confirm electrically tight monolayer formation. Transwell inserts were mounted into Ussing chambers and the short circuit current (I_sc_) was measured with the VCC MC8 multi-channel voltage current clamp (Physiologic Instruments, Venice, FL, USA) under voltage clamp condition. Cells were bathed in Ringer’s solution (in mM: 135 NaCl, 5 HEPES, 0.6 KH_2_PO_4_, 2.4 K_2_HPO_4_, 1.2 MgCl_2_, 1.2 CaCl_2_, 5 D-Glucose adjusted to pH 7.4) initially on both sides while maintaining the solution at 37 °C and continuously circulating with compressed air. After baseline recordings, apical side solution was replaced with low Cl^-^ solution (in mM: 135 Na-Gluconate, 5 HEPES, 0.6 KH_2_PO_4_, 2.4 K_2_HPO_4_, 1.2 MgCl_2_, 1.2 CaCl_2_, 5 D-Glucose adjusted to pH 7.4) to create a transepithelial chloride ion gradient. Then, 100 µM amiloride was added to block epithelial sodium channels. To assess CFTR-mediated Cl^-^ current, 10 µM forskolin and 100 µM 3-isobutyl-1-methlyxanthine (IBMX) were added to activate CFTR, followed by 20 µM CFTR inhibitor-172 (CFTR_Inh_-172) to inhibit CFTR. 1 µM ivacaftor (I, VX-770) was added acutely in-between CFTR activators and inhibitor addition for CFTR potentiation. Data were acquired with Acquire & Analyze 2.3 software (Physiologic Instruments, Venice, FL, USA). The area under the curve (AUC) between additions of CFTR activators and CFTR inhibitor was used to determine functional rescue of CFTR activity.

### CFTR RT-qPCR

Total RNA was isolated from cells with the Monarch Total RNA Miniprep Kit (New England BioLabs, T2010S) according to manufacturer’s instruction and quantitated with a NanoDrop One^c^ Spectrophotometer (Thermo Fisher Scientific, Waltham, MA, USA). One-step reverse transcriptase and quantitative PCR (RT-qPCR) was performed using the Luna Universal One-Step RT-qPCR Kit (New England BioLabs, E3006E) according to manufacturer’s protocol. Briefly, 10 µl 2x Luna Universal Probe One-Step Reaction Mix, 1 µl 20x Luna WarmStart RT Enzyme Mix, 1 µl 20x CFTR-specific primers and probe, 1 µl TBP-specific primers and probe, 150 ng of template RNA and nuclease-free water were mixed in a final volume of 20 µl. Cycle conditions were one cycle of 10 min at 55°C and one cycle of 3 min at 95°C followed by 40 cycles of 15 s at 95°C and 30 s at 60°C. All samples were run in triplicate, and a no-template control (NTC) reaction was included as a negative control. CFTR transcript abundance relative to TBP was calculated using the comparative Ct method, 2^-ΔΔCt^. The following target-specific primers and probe with the final concentration of 500 nM each primers and 250 nM probe were purchased from Integrated DNA Technologies (Coralville, IA, USA): human CFTR-specific primers and probe (Probe: 5’-/56-FAM/TGCTTGTTT/ZEN/TAGAGTTCTTCTAATTATTTGGTATGTTACT/3IABkFQ/-3’; Primer 1: 5’-TTGCTGCTTGATGAACCCA-3’; Primer 2: 5’-CATTGCTTCTATCCTGTGTTCAC-3’) and rat TBP-specific primers and probe (Probe: 5’-/5TET/TGTTGACCC/ZEN/ACCAGCAGTTCAGT/3IABkFQ/-3’; Primer 1: 5’-TGTGAAGTTCCCCATAAGGC-3’; Primer 2: 5’-GGAGAACAATTCTGGGTTTGATC-3’). RT-qPCR was run on the QuantStudio 3 Real-Time PCR System (Applied Biosystems, Waltham, MA, USA) and analyzed with QuantStudio Design & Analysis Software v1.5.1 (Applied Biosystems, Waltham, MA, USA).

### REP1 cloning and transfection

REP1 cDNA with a C-terminal Nluc fusion was cloned via Gibson assembly downstream of a short ubiquitin C (UbC) promoter in pUC57 mini (DNA sequence shown in “pDNA seqs” tab of the Supplemental Data) as described previously (16). PTCs were introduced into the REP1 cDNA plasmid using PCR based site-directed mutagenesis. The REP1 expression plasmids were co-transfected along with ACE-tRNA plasmids into HEK293T cells in 6-well format using Calfectin as described above, or in 96-well format using Lipofectamine 2000 as described above. As REP1 in-gel luminescence and bulk luminescence (i.e. 96-well format) gave similar results (Fig. S6), we opted to use the higher throughput 96-well format for screening ACE-tRNA function across PTCs.

### Isolation of DNA for Leu and Ser families and transfection conditions

To test the function of Leu and Ser isodecoder families across cell lines we isolated a clone of each family member from the original screen plasmid DNA by re-transforming and picking a single colony. All ACE-tRNA^Leu^_UGA_ and ACE-tRNA^Ser^_UGA_ sequences from each miniprep were verified by Sanger sequencing. For transfection of HepG2 cells, after trypsinization, the cell suspension was passed through a 200 μL pipette tip on the end of a serological pipette to provide adequate disruption into single cell suspension. DNA was transfected in 96-well format and Dual Luciferase assays were performed as described above. To allow for comparison between cell lines, data for each cell line was normalized for each family (Leu or Ser) to the tRNA body sequence that exhibited the highest nonsense suppression efficiency.

### DNA concentration dependence of original and optimized ACE-tRNA cassettes

Two different two-fold serial dilution series were performed for each of the original and optimized ACE-tRNAs shown in Figure 5, starting with 75 ng/μL or 50 ng/μL with pNanoRePorter 2.0 held constant at 25 ng/μL. Each DNA condition was transfected in 96-well format, and the Dual Luciferase assay was performed as described above. The data were fit according to the equation Normalized Suppression Ratio = (Sup_max_ * [DNA])/(DD_50_ + [DNA]) (Fig. S8), with Sup_max_ and DD_50_ generally corresponding to efficacy and potency respectively.

### Western blotting of aminoacyl-tRNA synthetases from cell lines

Lysate from each cell line was isolated by mechanical scraping in RIPA buffer as described above. To perform the western blot, 50 μg of total protein was resolved by SDS-PAGE (Biorad, Cat. #4568083), the protein was imaged in the gel by total protein stain, and transferred to PVDF (Millipore, IPFL85R) in Towbin’s transfer buffer (25 mM Tris, 192 mM glycine, 20% methanol) at 50 V for 1 hour. The membrane was blocked in Everyblot blocking buffer (Biorad, Cat. #12010020) for 1 hr at RT with rocking, each primary antibody (1:1000 dilution in 50:50 v:v blocking buffer:TBST) was incubated overnight at 4 °C with rocking, the membrane was washed 3x for 15 min each with rocking in TBST (7.5 mM NaCl, 50 mM Tris, pH 7.4, 0.1% Tween 20), incubated in secondary antibody (1:5000 dilution in 50:50 v:v blocking buffer:TBST) for 1 hr at RT, and the wash steps were repeated as above. The primary antibodies used were LARS (Novus Biologicals, NB557185), RARS (Invitrogen Monoclonal Antibody (C9), PIMA543616), and SERRS (Novus Biologicals, NB559498). The secondary antibodies used were Goat anti-mouse IgG (H+L) Secondary Antibody, HRP (Thermo Fisher, 32430) and Goat anti-rabbit IgG (H+L) Secondary Antibody, HRP (Thermo Fisher, 65-6120). The blot was imaged using chemiluminescence detection reagent (Thermo Fisher, 34096) on a Chemidoc imager, and protein abundance was determined by densitometry using Image Lab (6.1.0). To avoid introducing artifacts during comparison between different cell lines, a housekeeping protein was deliberately not used to normalize between samples, instead total protein stain was used to normalized between samples.

## RESULTS

### A screen of all human nonsense suppressor tRNAs yields ACE-tRNAs with a range of efficiencies

To screen all high-confidence human tRNAs with unique sequences (36) for nonsense suppression efficiency, we employed a similar approach as to those demonstrated previously (3,33). Three separate PTC reporter high-throughput cloning and screening vectors were cloned for each PTC (UAA, UAG, and UGA) containing a PTC-interrupted-Nanoluciferase (Nluc), a WT firefly luciferase (Fluc) to serve as a transfection control, and a tRNA expression cassette containing a CcdB negative selection marker for high throughput cloning, with errors (∼10%) only stemming from oligo production (Fig. S1B). In all cases negative control plasmids containing a scrambled ACE-tRNA were used to measure background PTC suppression/readthrough (Fig. S1C). Each ACE-tRNA was ordered as dsDNA oligonucleotides, cloned into the screening vector, transformed, miniprepped, transfected in HEK293T cells, and 24 hrs later subjected to dual-luciferase assay (Fig. S1D). To account for the possibility that the amino acid inserted at this site of the PTC in Nluc may have an impact on the Nluc activity, we cloned 20 reporters with each amino acid expressed at the PTC site (Fig. S1F). While there was a modest amino-acid-dependent impact on Nluc function, we did account for this effect to allow for direct comparison between the function of each ACE-tRNA according to the equation shown (Fig. S1G).

A range of PTC suppression efficiencies were demonstrated by the human tRNAs (Fig. 1). Fundamentally nonsense suppression efficiency following ACE-tRNA conversion is dependent on the ability of the endogenous aminoacyl-tRNA synthetase (aaRS) to accept the substitutions in the anticodon required to convert the tRNA to a nonsense suppressor tRNA. However, the aminoacylated tRNA must retain efficiency at all subsequent steps in translation as well. By screening ACE-tRNA function in human cells, the function of each ACE-tRNA within the context of the entire human translational process is determined.

**Figure 1.**
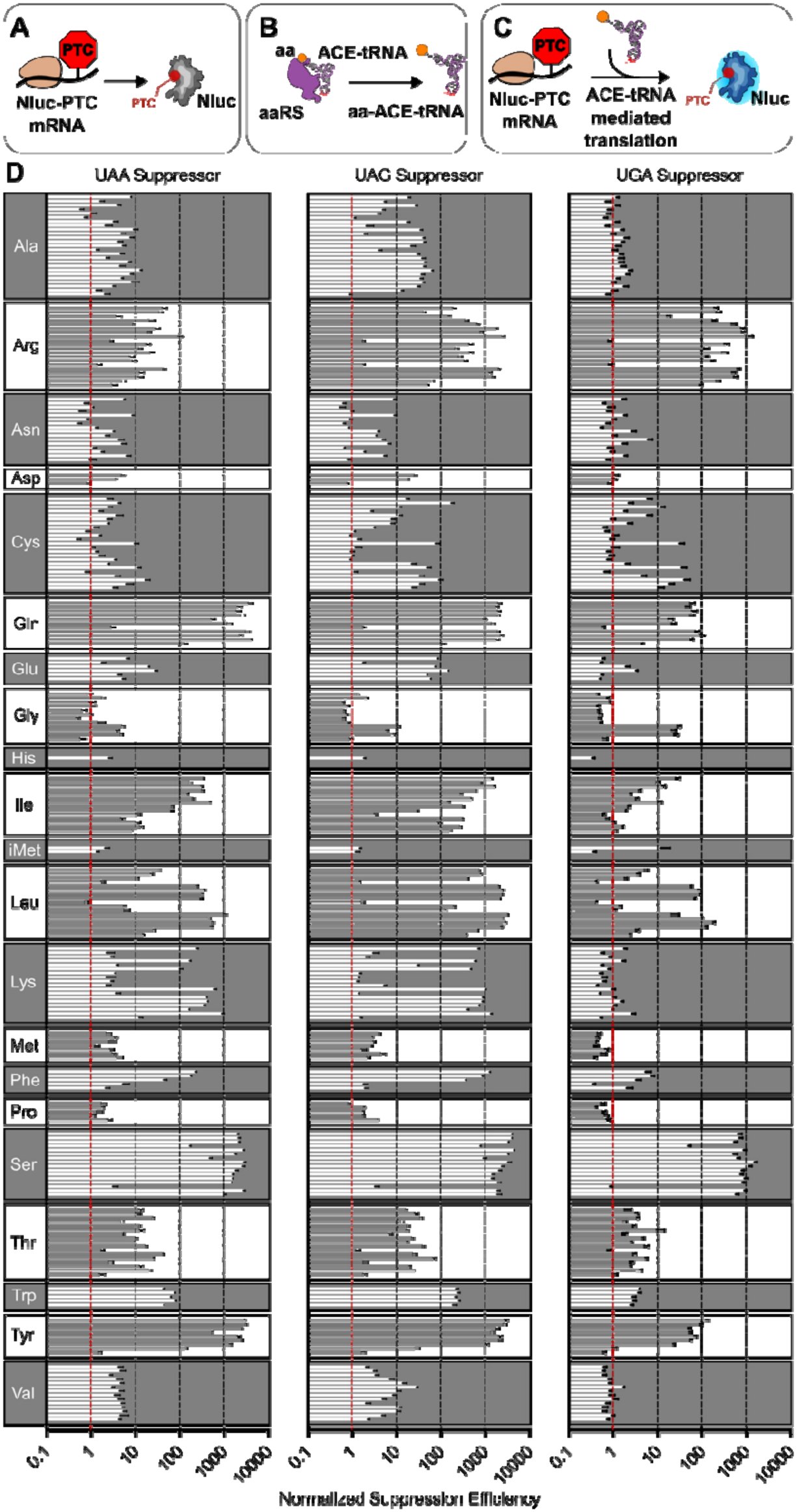
The nonsense suppression efficiency for all unique human tRNAs was determined by dual-luciferase assay. (**A**) Translation of PTC-interrupted Nanoluciferase (PTC-Nluc) results in a truncated and non-luminescent Nluc. (**B**) ACE-tRNAs with the anticodon sequence altered to suppress a PTC are often still aminoacylated by their cognate aminoacyl-tRNA synthetase (aaRS) to form a translationally active aminoacylated ACE-tRNA (aa-ACE-tRNA). (**C**) Functional ACE-tRNAs, when co-delivered with the PTC-Nluc, result in efficient suppression of the PTC on the ribosome. Expression of full-length Nluc then results in luminescence in crude human cell extract. (**D**) Each human ACE-tRNA had the anticodon converted to a UAA, UAG, and UGA suppressor respectively, was cloned into a high-throughput cloning and screening vector, was transfected into HEK293T cells, and the nonsense suppression efficiency of each was determined by Nluc-PTC luminescence (Fig. S1). Each parent tRNA isoacceptor family is grouped together with the amino acid indicated to the left. The data presented here are the average of four independent transfections and luminescence assays (N = 4), displayed on a Log_10_ scale, with the error represented as S.E.M. The red dotted lines represent background PTC readthrough in the absence of ACE-tRNA treatment, following transfection of a dual-luciferase plasmid containing a scrambled negative control ACE-tRNA. The normalized suppression efficiency is calculated as per the equation shown in Figure S1G.

Employing a parallel approach, a lentivirus screen of epegRNAs for prime editing to convert each human tRNA to a nonsense suppressor was tested and recently published (11). This approach (prime editing-mediated readthrough of PTCs, PERT) differed in that the tRNA was installed at one-to-several copies and the reporter gene (PTC-interrupted GFP) was genomically encoded. When comparing efficiencies of suppressor tRNAs between the two screens (Fig. S2), hits identified in the PERT screen generally also performed well in the transient Nluc-PTC screen shown here. However, many hits from the screen shown here did not show high nonsense suppression efficiency in the PERT screen. Likely, this discrepancy is because the PERT approach relies on the efficiency of prime editing conversion of each genomically encoded tRNA, not solely the ability of the edited tRNA sequence to suppress stop codons. In general, the Nluc-PTC transfection screen shows a wider range of nonsense suppression efficiencies, which could be expected as many more copies of the tRNA and reporter transgenes are delivered to the cell nucleus. Therefore, this approach allows for more moderate suppressors to demonstrate suppression above background. It also highlights the necessity of performing screens to identify functional ACE-tRNAs in the proper context for which they will be used as a therapeutic approach.

### The most efficient UGA suppressor ACE-tRNAs can rescue CFTR p.G542X in excess of the therapeutic threshold

Given the demonstrated fidelity of the ACE-tRNA approach (37,38), it has typically been envisioned as a seamless rescue of the PTC, that is a reversion to the WT amino acid that was at that site in the protein prior to introduction of a mutation. However, the therapeutic landscape is decidedly more complex as ACE-tRNAs display a range of suppression efficiencies (Fig. 1) and PTC sites display a range of permissivity to amino acid substitution. Indeed, some amino acid substitutions can even result in a protein gain-of-function or hypermorphic variants (39–41). With this in mind, we screened the top 10 most efficient UGA suppressor ACE-tRNAs for full-length rescue of CFTR p.G542X. A plasmid encoding human ubiquitin C (UbC)-driven CFTR expression with an N-terminal Nluc tag was used to measure full-length CFTR expression following separation by denaturing polyacrylamide gel electrophoresis (SDS-PAGE) (6).

The p.G542X CFTR plasmid, a plasmid expressing 4 copies of the respective ACE-tRNA, and a sfGFP expression plasmid used as a transfection control were co-transfected in HEK293T cells. Total protein was resolved by SDS-PAGE with CFTR expression determined by in-gel Nluc luminescence and sfGFP expression determined by in-gel fluorescence (Fig 2A-B, S3). CFTR is glycosylated during protein biosynthesis with mature, fully-glycosylated CFTR (C-band) and core-glycosylated CFTR (B-band) (42,43). To determine whether each ACE-tRNA had a differential impact on nonsense suppression in CFTR p.G542X as opposed to Nluc-PTC, we plotted G542X C-band rescue as compared to Nluc rescue (Fig. 2C). Generally, the ACE-tRNAs tested rescued more Nluc-PTC as compared to CFTR p.G542X, which likely reflects the tolerance of the G542 amino acid site to conversion to other amino acids (Fig. S5A). However, it is also known that the local mRNA sequence context of the PTC impacts nonsense suppression efficiency (44–46), which may explain some of the discrepancies seen between CFTR p.G542X and Nluc-PTC (local PTC mRNA contexts shown in Table S1). It could also be that the amino acid substitution at p.G542 has an impact on channel maturation or stability, so to isolate this effect we cloned each of the p.G542 protein variants for each ACE-tRNA that rescue full-length CFTR expression above the therapeutic threshold and quantified the CFTR mRNA expression (Fig. S4) channel function by measuring short circuit chloride conductance using the Ussing chamber assay in the absence and presence of CFTR modulators elexacaftor, tezacaftor, and ivacaftor (ETI) (47) (Fig. 2D).

**Figure 2.**
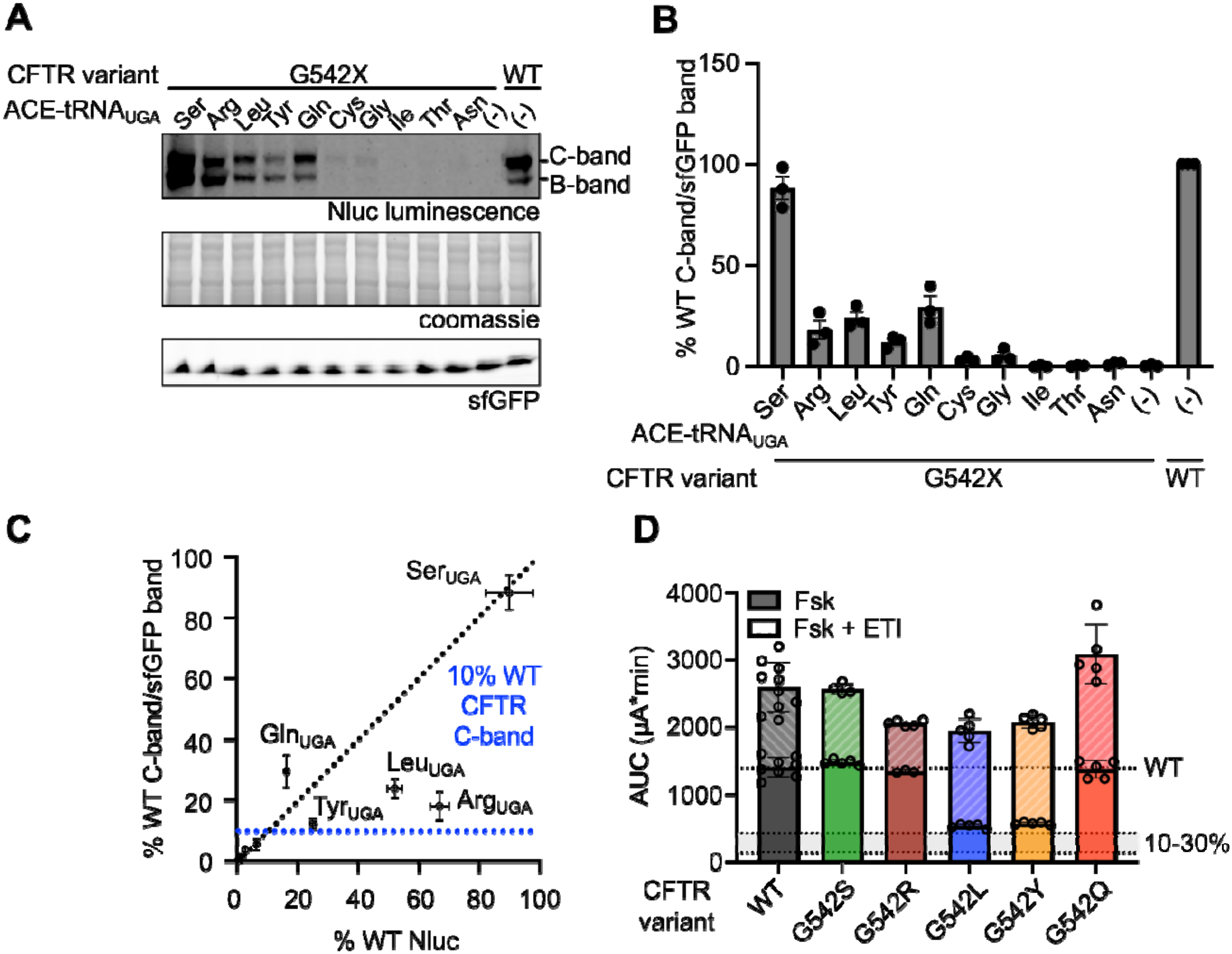
The top 10 highest efficiency ACE-tRNA_UGA_ were tested for their ability to rescue the most common CF-causing PTC, *CFTR* p.G542X. A plasmid expressing WT- or p.G542X-*CFTR* cDNA with an N-terminal Nluc tag was co-transfected in HEK293T cells along with a plasmid expressing four copies of each of the top 10 most efficient ACE-tRNA_UGA_, or a scrambled negative control (-), along with a WT-sfGFP transfection control. (**A**) Cells were lysed in RIPA buffer, resolved by SDS-PAGE, and the gel was subjected to Nluc imaging to determine relative expression of CFTR. The gel was also subjected to GFP imaging to provide a means to normalize for transfection efficiency. (**B**) Relative CFTR C-band expression (fully mature glycosylation state) for each ACE-tRNA_UGA_-treated sample was quantified by band densitometry and compared to WT expression on the same gel. CFTR expression was normalized to sfGFP expression for each sample. Data shown are the average of three separate transfections (N = 3) with the error bars representing S.E.M. (**C**) As rescue of G542X CFTR C-band following ACE-tRNA_UGA_-treatment depends on both ACE-tRNA efficiency and tolerability of the encoded amino acid at p.G542 in the CFTR protein, we compared rescue of CFTR-p.G542X to the Nluc-PTC reporter to the respective WT protein. A 10% rescue of CFTR is indicated as this is likely the lower of level of treatment expected to show clinical benefit. Data shown are the average of three separate transfections (N = 3) with the error bars representing S.E.M. (**D**) To directly test the influence of amino acid substitutions at p.G542 on CFTR function, we cloned these CFTR variants, selected for stable expression in FRT cells, and determined CFTR function by closed-circuit chloride conductance using Ussing chamber measurements. Data represent CFTR function following forskolin activation (solid bars) and after treatment with the CFTR modulators elexacaftor, tezacaftor, and ivacaftor. Data shown are the average of at least five separate measurements (N >= 5), with data points shown on graph and the error bars representing S.E.M.

### Common REP1 PTCs support both seamless rescue and rescue by platform ACE-tRNAs

To test for rescue of expression of full-length PTC-containing REP1 we appended a C-terminal Nluc tag. Initially we wanted to test whether it would be necessary to perform in-gel luminescence to accurately quantify rescue of full-length REP1 or if we could instead measure rescue by dual-luciferase assay. Ultimately the quantification of REP1 rescue showed similar results, so we opted to use the higher throughput dual-luciferase assay (Fig. S6). We selected 10 different REP1 PTCs to test, which represent some of the most common disease-causing PTC variants across a breadth of REP1 amino-acid-to-PTC variants. While Arg (CGA>UGA) is the most common PTC variant across all genetic disease (1), we decided to only include 3 of the most common ArgUGA variants to allow for testing a greater diversity of variants.

To test full-length rescue of REP1 PTC variants we co-transfected a plasmid expressing 4 copies of each ACE-tRNA, UbC-driven REP1-PTC-Nluc, and a plasmid expressing a UbC-driven Fluc as a transfection control (Fig. 3A). These plasmids were co-transfected into HEK293T cells and after 24 hours the cells were subjected to dual-luciferase assay. In each case for the 10 PTC variants selected, we tested seamless rescue, that is the ACE-tRNA which reverts the PTC to the original amino acid at that position in the protein. We also tested the two platform ACE-tRNAs, ACE-tRNA^Leu^ and ACE-tRNA^Ser^, which have demonstrated efficient suppression for all three PTCs (UAA, UAG, and UGA)(37). It is well recognized in the field that rescue of full-length protein expression of REP1 is the crucial factor for therapeutic impact and that protein variants are well-tolerated. This is supported by the fact that very few pathogenic missense mutations have been identified in REP1 (1). While seamless rescue in some cases outperformed each of the platform ACE-tRNAs (R253UGA, R267UGA, R293UGA, and Y308UAG), in all cases the platform ACE-tRNAs were able to rescue full-length REP1 expression in excess of the expected therapeutic threshold, and in half of the cases performed better than seamless rescue (W58UAG, K234UAG, E382UAA, C406UGA, and Q422UAG) (Fig. 3B). With this in mind, we set out to further test the platform approach using the sequence-optimized (Opt) versions of ACE-tRNA^Leu^, ACE-tRNA^Ser^, and ACE-tRNA^Arg^, which had been developed previously (33). In all cases co-transfection of the OptACE-tRNAs provided rescue of full-length REP1 in excess of the therapeutic threshold. OptACE-tRNA^Ser^ was a standout, providing rescue of REP1 PTC variants in the range of ∼50-100% of WT REP1 expression (Fig. 3C). This supports the potential utility of the platform ACE-tRNAs for the treatment of choroideremia across a breadth of common PTC variants.

**Figure 3.**
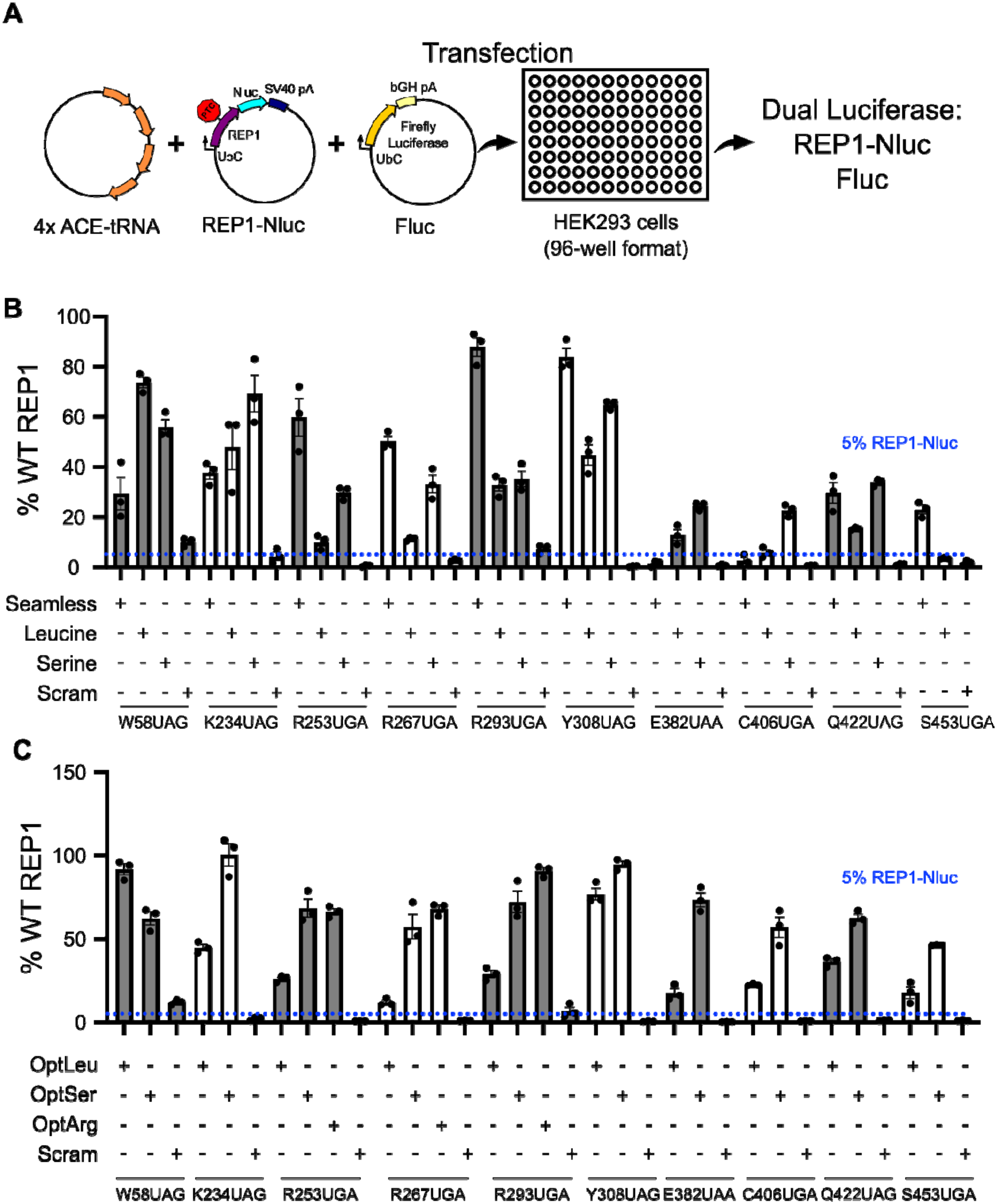
Common REP1 PTCs are amenable to rescue by platform ACE-tRNAs. (**A**) For high-throughput assessment of ACE-tRNA treatment for the rescue of REP1 PTCs, a C-terminal Nluc tag was appended on REP1 containing 1 of 10 common REP1 PTCs. To test ACE-tRNA-dependent rescue of REP1 these plasmids, as shown above, were co-transfected in HEK293T cells with PTC rescue and transfection efficiency assessed by dual luciferase assay (Promega). (**B**) Each REP1-PTC was co-transfected with the ACE-tRNA that returns the WT amino acid at that position (seamless rescue) or either the platform ACE-tRNA^Leu^ or platform ACE-tRNA^Ser^. A 5% rescue of REP1 WT is indicated as this is likely to show clinical benefit. (**C**) As the REP1-PTCs were amenable to the platform ACE-tRNA approach, optimized (Opt)ACE-tRNA^Arg^, OptACE-tRNA^Leu^, and OptACE-tRNA^Ser^ were also tested with these REP1-PTC variants. In all cases data shown are the average of three separate transfections (N = 3) with the error bars representing S.E.M.

### ACE-tRNA^Leu^_UGA_ and ACE-tRNA^Ser^_UGA_ isoacceptors show similar nonsense suppression efficiencies across several different cell lines

Nonsense mutations leading to PTCs present as a common mechanism across genetic disease affecting humans. As these diseases affect many cell types across different tissues in different organs, it would be expected that ACE-tRNAs are being developed for delivery to a variety of cell types to cover the many genetic diseases. Currently there is evidence that ACE-tRNAs function across a range of tissues in mouse models, including skeletal muscle (3,10), heart (9,11), liver (9–11), lung (5), and brain (11). We wanted to test all isoacceptors for both ACE-tRNA^Leu^_UGA_ and ACE-tRNA^Ser^_UGA_ in a head-to-head manner to see if cell-type dependence of nonsense suppression efficiency can be expected to play an outsized role in the development of therapeutics. To that end, we isolated clones of each of member of the ACE-tRNA^Leu^_UGA_ and ACE-tRNA^Ser^_UGA_ isoacceptor families and transfected them in cell lines derived from human embryonic kidney (HEK293T), human bronchial epithelium (16HBE14o-), human liver (HepG2), human cervical epithelium (HeLa), and Fischer rat thyroid (FRT).

In general, isoacceptor families demonstrated similar trends both within and between isodecoder families in the cell lines tested (Figure 4). A notable exception is the tRNA-Leu-CAA isodecoder family, which in most cell lines showed notably lower efficiency than the tRNA-Leu-TAA isodecoder family, except in 16HBE14o- cells. While the ACE-tRNA genes are expressed episomally and would not be expected to be controlled by large-scale genomic regulation, differences in expression of transcription factors associated with tRNA transcription have been noted across human cell types (48), which may play a role in explaining this discrepancy. In all cases functional or non-functional ACE-tRNA identities were consistent across cell lines. In summary, it appears that while there are modest differences in nonsense suppression efficiency across cell lines between ACE-tRNAs identified in this screen, hits could reasonably be expected to function across many human cell types when delivered as therapeutic viral (9) or non-viral vectors (16).

**Figure 4.**
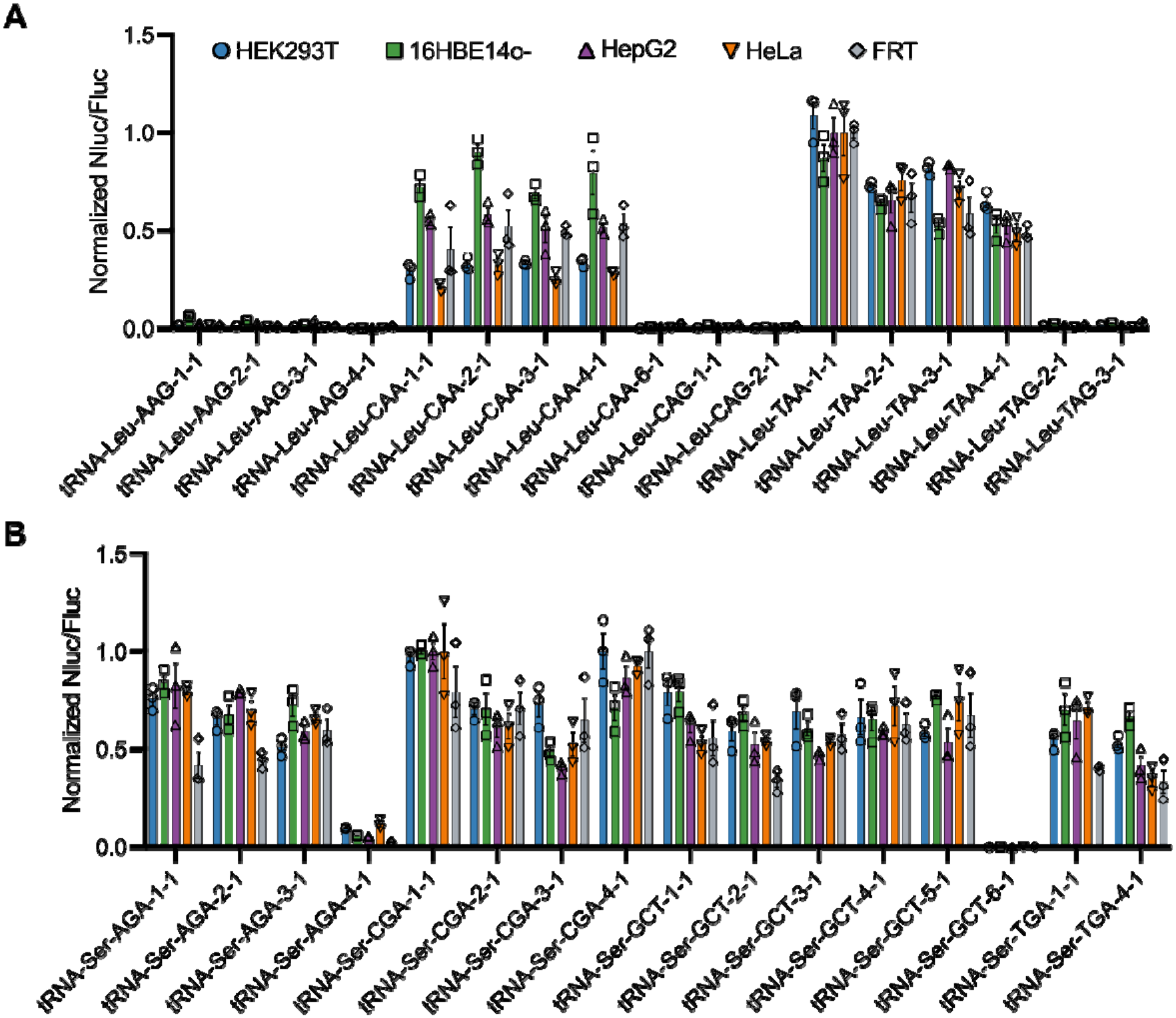
ACE-tRNA^Leu^_UGA_ and ACE-tRNA^Ser^_UGA_ isoacceptors show similar nonsense suppression efficiencies when transfected in several different cell lines. Each unique ACE-tRNA^Leu^_UGA_ (**A**) and ACE-tRNA^Ser^_UGA_ (**B**) in the dual-luciferase screening plasmid was transfected in the cell lines noted above. Nonsense suppression efficiency was determined by the ratio of Nluc-PTC/Fluc for each ACE-tRNA, which was then normalized to the most efficient tRNA for each isoacceptor and cell line. In all cases the data are presented as the average of three independent transfections (N = 3) with the error bars representing S.E.M.

### Optimized ACE-tRNAs show higher efficiency nonsense suppression across several different cell lines

Previous efforts by us (33) and others (5,11,49,50) have yielded ACE-tRNAs with optimized (Opt) sequences, which resulted in ACE-tRNA expression cassettes with less DNA required to produce a given nonsense suppression response (increased potency) or a higher maximal suppression efficiency (increased efficacy) (Fig. S7). Here, we wanted to test the influence of these optimized sequences across cell lines to ensure that the OptACE-tRNAs maintain increased potency or efficacy across cell types. As arginine (CGA>TGA) is the most common PTC across all genetic disease (1) and ACE-tRNA^Leu^ and ACE-tRNA^Ser^ have the potential to serve as platform therapeutics, we performed a serial dilution of OptACE-tRNA^Arg^_UGA_, OptACE-tRNA^Leu^_UGA_, OptACE-tRNA^Ser^_UGA_ and transfected each into the previously mentioned cell lines (Fig. 5A). The DNA-dependence for each Opt- and original ACE-tRNA was fit (Fig. S8) with the DD_50_ serving as a measure of the potency and Sup_max_ serving as a measure of the efficacy (Table S2). In almost all cases, the OptACE-tRNA displayed better potency, efficacy, or both. The only outlier was OptACE-tRNA^Arg^_UGA_, which displayed the same nonsense suppression potency and efficacy as compared to the original ACE-tRNA^Arg^_UGA_ in HeLa cells (Fig. 5A).

**Figure 5.**
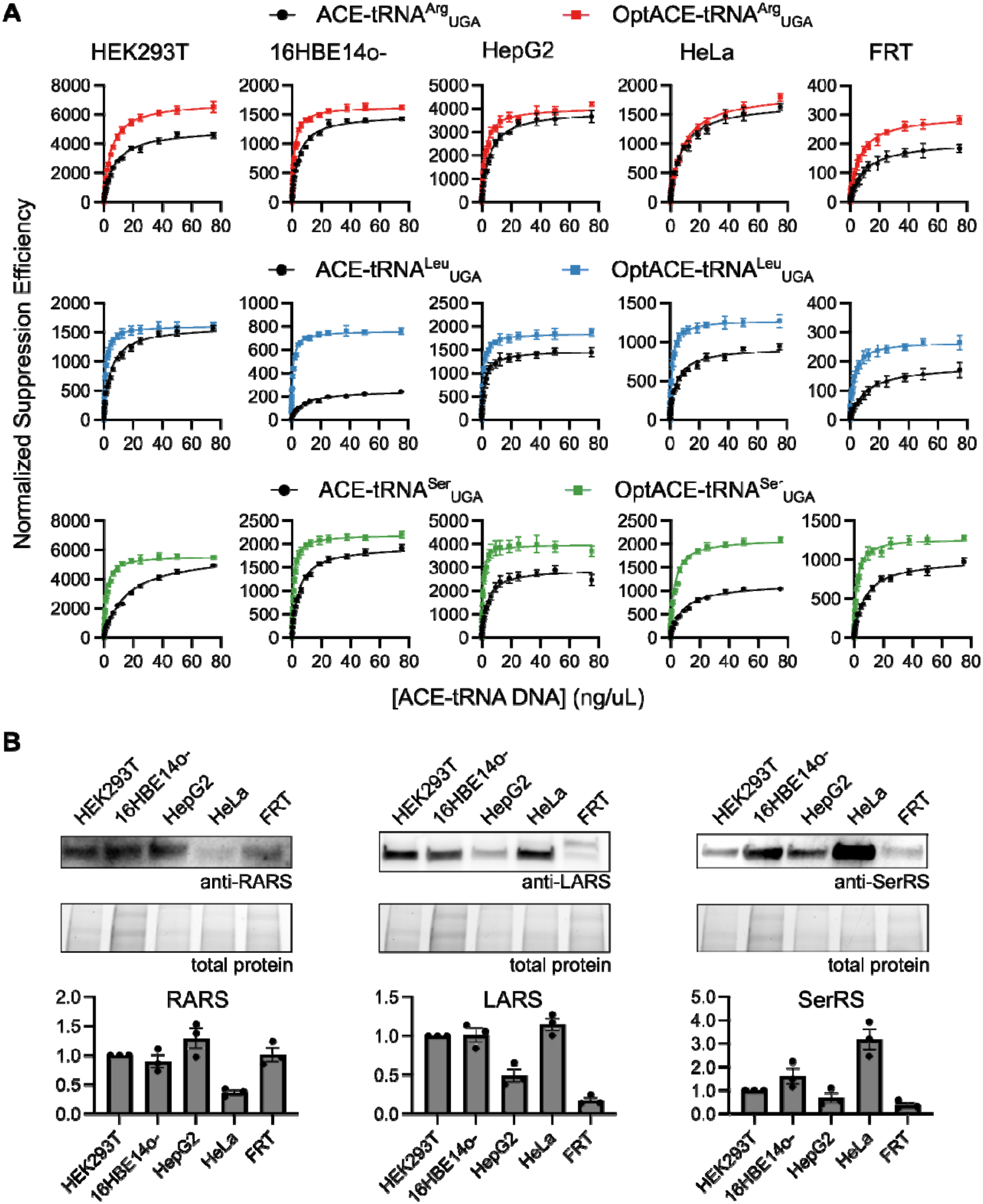
Optimized ACE-tRNAs display different DNA-dose-dependent nonsense suppression efficiencies when transfected in several different cell lines. (**A**) A range of concentrations of either original (black data points) or optimized (colored data points) ACE-tRNAs were transfected in (from left to right) HEK293T, 16HBE14o-, HepG2, HeLa, or FRT cells. The original and optimized (Opt) ACE-tRNAs tested were OptACE-tRNA^Arg^_UGA_ (red), OptACE-tRNA^Leu^_UGA_ (blue), or OptACE-tRNA^Ser^_UGA_ (green). The data presented here are the average of six independent transfections and luminescence assays (N = 6), with the error represented as S.E.M. The normalized suppression efficiency is calculated as per the equation shown in Figure S1G and the data were fit according to the equation shown in Figure S8, with fit parameters shown in Table S2. (**B**) Total protein from each of the cell lines was subjected to western blotting with antibodies targeting either the arginyl-tRNA synthetase (RARS), leucyl-tRNA synthetase (LARS), or seryl-tRNA synthetase (SerRS). Abundance of each aaRS was quantified by band densitometry and normalized to total protein stain. The data presented here are the average of three independent blots (N = 3), with the error represented as S.E.M.

While our previous work has demonstrated that the increased potency and efficacy of the OptACE-tRNAs is largely mediated by increased transcription of the ACE-tRNA from the optimized expression cassette (33), we also wanted to see if any of the trends noted in the OptACE-tRNA function were mirrored in the expression of the cognate aaRS across the cell lines. While the abundance of each aaRS did vary up to several-fold across cell lines, similar trends between aaRS expression and increases in OptACE-tRNA potency and efficacy were, in general, not observed (Fig. 5B, S9). While lower expression of RARS in HeLa cells, could be envisioned as a bottleneck leading to the muted response of the OptACE-tRNA^Arg^_UGA_ evident in HeLa cells, a similar low expression level of SerRS in FRT cells does not appear to have the same effect on OptACE-tRNA^Ser^_UGA_. Based on the available evidence, it appears that the differences seen across cell lines and between Opt- and original are largely based on differences in transcription of the ACE-tRNA or optimized interactions with other components of the translational apparatus.

## DISCUSSION

After screening all unique human tRNAs as ACE-tRNAs across all three stop codons, some tRNA families displayed low-to-moderate PTC suppression efficiency for all anticodon reassignments, including Ala, Asn, Asp, His, Met, Pro, and Val. In contrast, others tolerated only certain anticodon substitutions (e.g. ACE-tRNA^Lys^_UAA_, ACE-tRNA^Lys^_UAG_), whereas others are not tolerated (e.g. ACE-tRNA^Lys^_UGA_). Further, within tRNA families this can vary, for instance tRNA-Leu-CAA and tRNA-Leu-TAA isodecoders tolerate conversion to UGA suppressors, while tRNA-Leu-AAG, tRNA-Leu-CAG, and tRNA-Leu-TAG, do not tolerate this conversion (Fig. 1, Fig. 4A). In still other cases such as ACE-tRNA^Ser^, members of all isodecoder families support conversion to a PTC suppressor tRNA even across all three PTCs (Fig. 1, Fig. 4B). These results highlight the necessity of conducting this screen in cultured human cells to determine which ACE-tRNAs will be functional when applied as a therapeutic.

For ACE-tRNA isoacceptor families displaying lower PTC suppression efficiency, several of the parent tRNA-aaRS pairs employ the entire anticodon triplet as an identity element, including Asn, Asp, His, and Met (51). In these cases, it is likely that tRNA-aaRS interactions are disrupted by conversion of the anticodon. Indeed, it has been previously shown that MARS mutants substituting several residues that normally exclude tRNAs containing non-Met anticodons allows for recognition of tRNA^Met^ UAA and UGA suppressors (52). Further, DARS requires binding of tRNA^Asp^ to the anticodon-binding domain, which stabilizes the loop that controls the proper positioning of Asp in the active site to catalyze aminoacylation of the tRNA (53). By the same token, however, aaRS-tRNA pairs encoding Cys, Gln, Ile, Trp, Lys, Phe, and Thr are also known to use the entire anticodon as an identity element, yet these tRNAs display moderate-to-high suppression efficiency for at least one PTC (Fig. 1). While tRNA^Pro^ and tRNA^Val^ do not use the entire anticodon as an identity element, the strong identity elements within their anticodons G_35_G_36_ (tRNA^Pro^) and A_35_ (tRNA^Val^) are incompatible with conversion to ACE-tRNAs (54).

For several tRNAs including tRNA^Ala^, tRNA^Leu^, and tRNA^Ser^ it is known that these aaRS-tRNA pairs do not employ the anticodon as an identity element. These isoacceptor families recognize up to 6 different codons and as such the high degeneracy of anticodons probably accounts for the unusual recognition elements used by the corresponding aaRS (51). SerRS and LARS recognize the long variable arms of tRNA^Ser^ and tRNA^Leu^ respectively, which are critical for discrimination between cognate and noncognate tRNAs (55,56). As the anticodon is not used for these interactions, it follows that ACE-tRNA^Leu^ and ACE-tRNA^Ser^ display high nonsense suppression efficiency across all three PTCs (Fig. 1). However, it has been previously noted (11,21,50), and is further confirmed in this study, that ACE-tRNA^Ala^ displays poor suppression efficiency, despite not using the anticodon as an identity element. tRNA^Ala^ is characterized by the strong identity element G_3_•U_70_ base pair in the acceptor stem (57). The available data suggests that more subtle perturbations to the translational apparatus beyond just aaRS-tRNA interactions account for ACE-tRNA^Ala^ displaying poor nonsense suppression efficiency.

*In vitro* transcribed human tRNA^Ala^ as a UAG suppressor was shown to be aminoacylated at a rate of ∼25% as compared to tRNA^Ala^ containing the endogenous anticodon, however *in vivo* this same tRNA^Ala^ UAG suppressor did not show efficient PTC suppression (21). A similar approach using a range of *in vitro* transcribed human tRNA^Ala^ UAG suppressors transfected in human cells demonstrated similarly poor *in vivo* suppression efficiency (50). Taken together the poor *in vivo* UAG suppression efficiency is not accounted for by either transcription of the sup-tRNA or aminoacylation, which leaves downstream steps in translation including transport to, binding to, and accommodation on the ribosome by the sup-tRNA^Ala^. Affinity of the tRNA on the ribosome is determined in large part by the interactions between the anticodon stem-loop with the small ribosomal subunit (58–60). It has been previously noted that human tRNA^Ala^ contains a U_32_-U_38_ pair in the anticodon stem which mediates a weak interaction with the ribosome. The U_32_-U_38_ interaction in conjunction with the necessary alterations to the anticodon to produce a sup-tRNA likely results in poor function on the ribosome (50). This conclusion is further supported by efforts to graft Ala identity elements onto a native UAG sup-tRNA.

tRNA^Pyl^ is a natural sup-tRNA found in several bacterial and archaeal species, which incorporates pyrrollysine (Pyl) in response to a UAG stop codon (61,62). tRNA^Pyl^ from *M. barkeri* natively contains the tRNA^Ala^ strong identity element G_3_•U_70_ base pair and has been previously shown to incorporate alanine at UAG stop codons when expressed in yeast cells (63). Recent work to engineer tRNA^Pyl^ from *M. alvus* has demonstrated that transplanting tRNA^Ala^ identity elements into the *Ma*tRNA^Pyl^ results in an efficient sup-tRNA^Ala^_UAG_ in *E. coli* and human cells (21). The success of this approach likely relies on the chimeric tRNA maintaining the tRNA^Ala^ identity elements for efficient charging with alanine and the elements from tRNA^Pyl^ which allow for efficient PTC decoding on the ribosome.

The ACE-tRNA suppression efficiency also depends on the mRNA context of the PTC. For instance, the level of REP1 rescued by ACE-tRNA^Arg^_UGA_ depends on the location of the CGA>UGA PTC (Fig. 3, Table S1), with the influence of local mRNA context on PTC readthrough efficiency shown previously (44,46). This concept is also applicable to the selectivity of ACE-tRNAs for PTCs over natural termination codons (NTCs) at the 3’ end of protein coding open reading frames. At face value there appears to be little to separate suppression of a PTC from that of an NTC, however a number of mechanisms built into translation ensure efficient translation termination at an NTC, which are generally not present at a PTC. These mechanisms include the local mRNA context which plays a role in efficiency of termination (44,46), in-frame stop codons which are often downstream of NTCs (64,65), the distance between the stop codon and the polyA binding protein (66,67), polyLys tracts in the mRNA leading to ubiquitination and degradation (68), non-stop decay (69), and readthrough of only a single type of stop codon by each ACE-tRNA (3). Currently available evidence suggests low levels of NTC readthrough whether investigating the presence of ribosomes in the 3’ UTR (3,5,9,21) or the presence of C-terminally extended peptides in the proteome (11). Further, no significant signs of increased cell death or upregulation of pro-apoptotic caspase 3/7 function were noted following treatment with ACE-tRNAs in cell culture (16). When treating mouse models of nonsense-associated disease no overt signs of toxicity were noted following delivery of ACE-tRNAs by systemic AAV delivery (9), RNA lipid nanoparticle delivery (5,8), or genomic installation via prime editing (11). All current evidence supports the existence of a therapeutic window for the safe and efficacious treatment of nonsense-associated diseases with ACE-tRNAs, although further pre-clinical and clinical studies are necessary to confirm this.

By screening all human tRNAs for all PTCs, we have expanded the repertoire of available ACE-tRNAs beyond that of all possible amino-acid-to-PTC conversions resulting from a single nucleotide substitution (Fig. S10). While the fidelity of most tested ACE-tRNAs is high enough that the original amino acid identity can be recovered at a PTC site (3,9,33), in the case of nonsense-associated diseases, partially rescuing full-length expression of the affected protein regardless of the amino acid incorporated at the site of the PTC is often enough to ameliorate symptoms. As an illustration, here we show that expression of CFTR with any of Ser, Leu, Arg, Gln, or Tyr at p.G542 rescues CFTR function in excess of the therapeutic threshold (Fig. 2D). When considering the development of an ACE-tRNA therapeutic, a platform approach, that is one where a single or a small handful of ACE-tRNAs would be used to rescue many PTCs, could be a more fruitful approach as it can streamline development and regulatory hurdles (70). ACE-tRNA^Leu^ and ACE-tRNA^Ser^ show particular promise as platform ACE-tRNAs as they possess high suppression efficiency for each of the PTCs (Fig. 1). Indeed, this approach has already shown promise with ACE-tRNA^Leu^_UGA_ demonstrating functional rescue for the top 4 most common CF-causing PTCs (6), and several other disease-causing PTCs (11). In terms of a therapeutic approach, rescue of protein expression can in certain circumstances tolerate even large alterations to the protein sequence including skipping of entire exons (71,72) or deletion of entire domains (73,74). Based on these considerations we would expect that the relatively conservative single amino acid substitution outlined by the ACE-tRNA platform approach will be well tolerated in many cases. Especially for proteins that serve as a molecular scaffold like dystrophin or REP1, for which the requirement in large part is simply presence of the protein in the cell. However, all PTCs will not be amenable to this approach as certain amino acids sites on certain proteins are required for function, for instance active site residues of enzymes. For these PTCs a more targeted approach will likely be required.

Here we screened all unique human tRNA sequences as ACE-tRNAs for suppression of all three stop codons in human cell culture. This revealed that suppression efficiency varies over a three order of magnitude range, with families that use the anticodon as an identity element largely resisting conversion and families that do not use the anticodon as an identity element showing the highest suppression efficiency (i.e. Leu and Ser). While the long-term goal of this screen was to generate a nonsense suppressor tRNA capable of seamlessly rescuing every amino acid at every PTC allowing for a precision therapeutic approach, the screen confirmed that Leu and Ser are the leading candidates for an ACE-tRNA platform therapeutic approach. As mRNA context impacts PTC suppression efficiency and some PTC sites require the native residue for protein function, future studies will need to determine the breadth of the ACE-tRNA precision and platform approaches. While in vivo delivery to affected tissues is still a critical and ongoing area of development, the results shown here provide therapeutic promise for the underlying ACE-tRNA approach to alleviate serious human genetic disease.

## DATA AVAILIBILITY

All of the results are presented in the Main Figures of the manuscript and Supplemental Data. The nucleotide sequences of each ACE-tRNA variant tested are documented in the Supplementary Data

## ACKNOWLEDGMENTS

We thank members of the Lueck Laboratory for reading and editing the manuscript and constructive discussion throughout the study. We would like to thank the Cystic Fibrosis Foundation Therapeutics Lab and Dr. Hillary Valley for providing the 16HBE14ge cell lines used in this study. This work was supported by Cystic Fibrosis Foundation Postdoctoral Fellowship (THRASH25F0-WEINBERG) and National Institutes of Health T32 Institutional Research Service Award (T32HL171029) to K.T. and Cystic Fibrosis Foundation Postdoctoral Fellowship (PORTER20F0) to J.J.P. The Throssell and Hillier Families and Choroideremia Research Foundation Research Award to J.J.P. and J.D.L. A Cystic Fibrosis Foundation research grant (000541256-SC001-Lue) and National Institutes of Health grant (R01 HL153988) to J.D.L.

## AUTHOR CONTRIBUTIONS

Z.C., K.T., J.D.L., and J.J.P. designed the study. Z.C., K.T., J.T.G., S.S., and J.J.P. performed experiments. Z.C., K.T., J.T.G, S.S., and J.J.P. analyzed the data and generated the figures. J.J.P. and J.D.L. wrote the manuscript. All authors read and revised the manuscript.

## REFERENCES

1. Landrum, M.J., Lee, J.M., Benson, M., Brown, G.R., Chao, C., Chitipiralla, S., Gu, B., Hart, J., Hoffman, D., Jang, W. et al. (2018) ClinVar: improving access to variant interpretations and supporting evidence. Nucleic Acids Res, 46, D1062–d1067.

2. Kurosaki, T., Popp, M.W. and Maquat, L.E. (2019) Quality and quantity control of gene expression by nonsense-mediated mRNA decay. Nat Rev Mol Cell Biol, 20, 406–420.

3. Lueck, J.D., Yoon, J.S., Perales-Puchalt, A., Mackey, A.L., Infield, D.T., Behlke, M.A., Pope, M.R., Weiner, D.B., Skach, W.R., McCray, P.B., Jr., et al. (2019) Engineered transfer RNAs for suppression of premature termination codons. Nat Commun, 10, 822.

4. Ko, W., Porter, J.J., Sipple, M.T., Edwards, K.M. and Lueck, J.D. (2022) Efficient suppression of endogenous CFTR nonsense mutations using anticodon-engineered transfer RNAs. Mol Ther Nucleic Acids, 28, 685–701.

5. Albers, S., Allen, E.C., Bharti, N., Davyt, M., Joshi, D., Perez-Garcia, C.G., Santos, L., Mukthavaram, R., Delgado-Toscano, M.A., Molina, B. et al. (2023) Engineered tRNAs suppress nonsense mutations in cells and in vivo. Nature, 618, 842–848.

6. Ko, W., Porter, J.J., Spelier, S., Sorensen, E.G., Bhatt, P., Gabell, J.T., van der Windt, I., Couch, T., Coote, K., Mense, M., et al. (2025) ACE-tRNAs are a platform technology for suppressing nonsense mutations that cause cystic fibrosis. Nucleic Acids Res, 53.

7. Specht, C., Tapia, A., Penrod, S., Soriano, G.A., Awawdeh, A., Alshawi, S.A., White, C.A., Beaudoin, J.D., Doud, E.H., Vargas-Rodriguez, O. et al. (2025) An engineered glutamic acid tRNA for efficient suppression of pathogenic nonsense mutations. Nucleic Acids Res, 53.

8. Chen, J., Zhou, M., Dong, S., Gong, F., Tennakoon, R., Seto, B.Y., Chen, Z.R., Zhou, Z.P., Pan, J., Xu, Y. et al. (2026) Nonviral delivery of chemically modified tRNA rescues nonsense mutations in cystic fibrosis. Science, 393, eaeb0054.

9. Wang, J., Zhang, Y., Mendonca, C.A., Yukselen, O., Muneeruddin, K., Ren, L., Liang, J., Zhou, C., Xie, J., Li, J. et al. (2022) AAV-delivered suppressor tRNA overcomes a nonsense mutation in mice. Nature, 604, 343–348.

10. Xu, M., Liu, H., Wang, J., Vieira, A.F.C., Zhou, X., Liu, N., Liang, J., Du, A., Chen, X., Xing, R. et al. (2026) An engineered UGA suppressor tRNA gene for disease-agnostic AAV delivery. Nat Biotechnol.

11. Pierce, S.E., Erwood, S., Oye, K., An, M., Krasnow, N., Zhang, E., Raguram, A., Seelig, D., Osborn, M.J. and Liu, D.R. (2025) Prime editing-installed suppressor tRNAs for disease-agnostic genome editing. Nature.

12. Omachi, K., Porter, J.J., Lueck, J.D. and Miner, J.H. (2025) Anticodon-edited tRNA enables translational readthrough of COL4A5 premature termination codons. PLoS One, 20, e0330804.

13. Lv, J., Li, Y., Hong, D., Shen, Y., Mi, Z., Liang, Q., Zheng, Z., Kong, B., Gao, W., Dou, Z. et al. (2026) Tetrahedral DNA nanostructure-delivered suppressor tRNA ameliorates nephropathy in COL4A5 nonsense mutation-mediated Alport syndrome mice. NAR Mol Med, 3, ugag029.

14. Chang, J.C. and Kan, Y.W. (1979) beta 0 thalassemia, a nonsense mutation in man. Proc Natl Acad Sci U S A, 76, 2886–2889.

15. Temple, G.F., Dozy, A.M., Roy, K.L. and Kan, Y.W. (1982) Construction of a functional human suppressor tRNA gene: an approach to gene therapy for beta-thalassaemia. Nature, 296, 537–540.

16. Porter, J.J., Ko, W., Sorensen, E.G., Cheung, Z., Thrasher, K., Couch, T., Gabell, J.T., Shwe, V., Hyatt, J., Licata, J.B. et al. (2026) Anticodon-edited transfer RNAs (ACE-tRNAs) encoded as therapeutic nonviral minimal DNA vectors. Nucleic Acids Res, 54.

17. Kiselev, A.V., Ostapenko, O.V., Rogozhkina, E.V., Kholod, N.S., Seit Nebi, A.S., Baranov, A.N., Lesina, E.A., Ivashchenko, T.E., Sabetskii, V.A., Shavlovskii, M.M. et al. (2002) [Suppression of nonsense mutations in the Dystrophin gene by a suppressor tRNA gene]. Mol Biol (Mosk), 36, 43–47.

18. Shi, N., Yang, Q., Zhang, H., Lu, J., Lin, H., Yang, X., Abulimiti, A., Cheng, J., Wang, Y., Tong, L. et al. (2022) Restoration of dystrophin expression in mice by suppressing a nonsense mutation through the incorporation of unnatural amino acids. Nat Biomed Eng, 6, 195–206.

19. Panchal, R.G., Wang, S., McDermott, J. and Link, C.J., Jr. (1999) Partial functional correction of xeroderma pigmentosum group A cells by suppressor tRNA. Hum Gene Ther, 10, 2209–2219.

20. Bordeira-Carrico, R., Ferreira, D., Mateus, D.D., Pinheiro, H., Pego, A.P., Santos, M.A. and Oliveira, C. (2014) Rescue of wild-type E-cadherin expression from nonsense-mutated cancer cells by a suppressor-tRNA. Eur J Hum Genet, 22, 1085–1092.

21. Awawdeh, A., Tapia, A., Alshawi, S.A., Dawodu, O., Gaier, S.A., Specht, C., Beaudoin, J.D., Tharp, J.M. and Vargas-Rodriguez, O. (2024) Efficient suppression of premature termination codons with alanine by engineered chimeric pyrrolysine tRNAs. Nucleic Acids Res, 52, 14244–14259.

22. Pezzini, S., Mustaccia, A., Aboa, P., Faustini, G., Branchini, A., Pinotti, M., Frasca, A., Porter, J.J., Lueck, J.D. and Landsberger, N. (2024) Engineered tRNAs efficiently suppress CDKL5 premature termination codons. Sci Rep, 14, 31791.

23. Blomquist, V.G., Niu, J., Choudhury, P., Al Saneh, A., Colecraft, H.M. and Ahern, C.A. (2023) Transfer RNA-mediated restoration of potassium current and electrical correction in premature termination long-QT syndrome hERG mutants. Molecular Therapy - Nucleic Acids, 34.

24. Beharry, A., Ward, C., Moore, H., Hoffman, Kyle S., Chan, Patricia P., Lowe, Todd M. and O’Donoghue, P. (2025) High-fidelity and differential nonsense suppression in live cells and a frontotemporal dementia allele with human transfer RNAs. Nucleic Acids Research, 53.

25. Fara, E., Pezzini, S., Arpaia, G., Frasca, A., Porter, J.J., Lueck, J.D. and Landsberger, N. (2026) Anticodon-engineered tRNAs restore full-length MeCP2 expression and function in Rett syndrome nonsense mutations. Front Neurol, 17, 1778877.

26. Wang, J.Y. and Doudna, J.A. (2023) CRISPR technology: A decade of genome editing is only the beginning. Science, 379, eadd8643.

27. Spelier, S., van Doorn, E.P.M., van der Ent, C.K., Beekman, J.M. and Koppens, M.A.J. (2023) Readthrough compounds for nonsense mutations: bridging the translational gap. Trends Mol Med, 29, 297–314.

28. Lauffer, M.C., van Roon-Mom, W., Aartsma-Rus, A. and Collaborative, N. (2024) Possibilities and limitations of antisense oligonucleotide therapies for the treatment of monogenic disorders. Commun Med (Lond), 4, 6.

29. Porter, J.J., Heil, C.S. and Lueck, J.D. (2021) Therapeutic promise of engineered nonsense suppressor tRNAs. Wiley Interdiscip Rev RNA, 12, e1641.

30. Anastassiadis, T. and Kohrer, C. (2023) Ushering in the era of tRNA medicines. J Biol Chem, 299, 105246.

31. Ignatova, Z. and Albers, S. (2025) Suppressor tRNAs as personalized therapy for nonsense mutation-associated pathologies. Pharmacol Ther, 274, 108919.

32. Chan, Patricia P., Lin, Brian Y., Mak, Allysia J. and Lowe, Todd M. (2021) tRNAscan-SE 2.0: improved detection and functional classification of transfer RNA genes. Nucleic Acids Research, 49, 9077–9096.

33. Porter, J.J., Ko, W., Sorensen, E.G. and Lueck, J.D. (2024) Optimization of ACE-tRNAs function in translation for suppression of nonsense mutations. Nucleic Acids Res, 52, 14112–14132.

34. Studier, F.W. (2005) Protein production by auto-induction in high density shaking cultures. Protein Expr Purif, 41, 207–234.

35. Valley, H.C., Bukis, K.M., Bell, A., Cheng, Y., Wong, E., Jordan, N.J., Allaire, N.E., Sivachenko, A., Liang, F., Bihler, H. et al. (2019) Isogenic cell models of cystic fibrosis-causing variants in natively expressing pulmonary epithelial cells. J Cyst Fibros, 18, 476–483.

36. Lowe, T.M. and Chan, P.P. (2016) tRNAscan-SE On-line: integrating search and context for analysis of transfer RNA genes. Nucleic Acids Res, 44, W54–57.

37. Lueck, J.D., Yoon, J.S., Perales-Puchalt, A., Mackey, A.L., Infield, D.T., Behlke, M.A., Pope, M.R., Weiner, D.B., Skach, W.R., McCray, P.B. et al. (2019) Engineered transfer RNAs for suppression of premature termination codons. Nature Communications, 10, 822.

38. Porter, Joseph J., Ko, W., Sorensen, Emily G. and Lueck, John D. (2024) Optimization of ACE-tRNAs function in translation for suppression of nonsense mutations. Nucleic Acids Research.

39. Chen, J., Thrasher, K., Fu, L., Wang, W., Aghamohammadzadeh, S., Wen, H., Tang, L., Keeling, K.M., Falk Libby, E., Bedwell, D.M. et al. (2023) The synthetic aminoglycoside ELX-02 induces readthrough of G550X-CFTR producing superfunctional protein that can be further enhanced by CFTR modulators. Am J Physiol Lung Cell Mol Physiol, 324, L756–l770.

40. Woodall, M., Tarran, R., Lee, R., Anfishi, H., Prins, S., Counsell, J., Vergani, P., Hart, S. and Baines, D. (2023) Expression of gain-of-function CFTR in cystic fibrosis airway cells restores epithelial function better than wild-type or codon-optimized CFTR. Mol Ther Methods Clin Dev, 30, 593–605.

41. Warnecke, T. (2026) Actually, what is a gain-of-function mutation? Genetics, 233.

42. Gregory, R.J., Cheng, S.H., Rich, D.P., Marshall, J., Paul, S., Hehir, K., Ostedgaard, L., Klinger, K.W., Welsh, M.J. and Smith, A.E. (1990) Expression and characterization of the cystic fibrosis transmembrane conductance regulator. Nature, 347, 382–386.

43. Gregory, R.J., Rich, D.P., Cheng, S.H., Souza, D.W., Paul, S., Manavalan, P., Anderson, M.P., Welsh, M.J. and Smith, A.E. (1991) Maturation and function of cystic fibrosis transmembrane conductance regulator variants bearing mutations in putative nucleotide-binding domains 1 and 2. Mol Cell Biol, 11, 3886–3893.

44. Wangen, J.R. and Green, R. (2020) Stop codon context influences genome-wide stimulation of termination codon readthrough by aminoglycosides. Elife, 9.

45. Bharti, N., Santos, L., Davyt, M., Behrmann, S., Eichholtz, M., Jimenez-Sanchez, A., Hong, J.S., Rab, A., Sorscher, E.J., Albers, S. et al. (2024) Translation velocity determines the efficacy of engineered suppressor tRNAs on pathogenic nonsense mutations. Nat Commun, 15, 2957.

46. Mangkalaphiban, K., Fu, L., Du, M., Thrasher, K., Keeling, K.M., Bedwell, D.M. and Jacobson, A. (2024) Extended stop codon context predicts nonsense codon readthrough efficiency in human cells. Nat Commun, 15, 2486.

47. Lopes-Pacheco, M. (2019) CFTR Modulators: The Changing Face of Cystic Fibrosis in the Era of Precision Medicine. Front Pharmacol, 10, 1662.

48. Zhang, G., Lukoszek, R., Mueller-Roeber, B. and Ignatova, Z. (2011) Different sequence signatures in the upstream regions of plant and animal tRNA genes shape distinct modes of regulation. Nucleic Acids Res, 39, 3331–3339.

49. Albers, S., Beckert, B., Matthies, M.C., Mandava, C.S., Schuster, R., Seuring, C., Riedner, M., Sanyal, S., Torda, A.E., Wilson, D.N. et al. (2021) Repurposing tRNAs for nonsense suppression. Nat Commun, 12, 3850.

50. Geslain, R. and Pan, T. (2010) Functional analysis of human tRNA isodecoders. J Mol Biol, 396, 821–831.

51. Giegé, R. and Eriani, G. (2021), Encyclopedia of Life Sciences. Wiley.

52. Schmitt, E., Meinnel, T., Panvert, M., Mechulam, Y. and Blanquet, S. (1993) Two acidic residues of Escherichia coli methionyl-tRNA synthetase act as negative discriminants towards the binding of non-cognate tRNA anticodons. J Mol Biol, 233, 615–628.

53. Giegé, R. and Springer, M. (2016) Aminoacyl-tRNA Synthetases in the Bacterial World. EcoSal Plus, 7.

54. Giege, R. and Eriani, G. (2023) The tRNA identity landscape for aminoacylation and beyond. Nucleic Acids Res, 51, 1528–1570.

55. Achsel, T. and Gross, H.J. (1993) Identity determinants of human tRNA(Ser): sequence elements necessary for serylation and maturation of a tRNA with a long extra arm. Embo j, 12, 3333–3338.

56. Breitschopf, K., Achsel, T., Busch, K. and Gross, H.J. (1995) Identity elements of human tRNA(Leu): structural requirements for converting human tRNA(Ser) into a leucine acceptor in vitro. Nucleic Acids Res, 23, 3633–3637.

57. Lovato, M.A., Chihade, J.W. and Schimmel, P. (2001) Translocation within the acceptor helix of a major tRNA identity determinant. Embo j, 20, 4846–4853.

58. Olejniczak, M., Dale, T., Fahlman, R.P. and Uhlenbeck, O.C. (2005) Idiosyncratic tuning of tRNAs to achieve uniform ribosome binding. Nat Struct Mol Biol, 12, 788–793.

59. McClain, W.H., Schneider, J., Bhattacharya, S. and Gabriel, K. (1998) The importance of tRNA backbone-mediated interactions with synthetase for aminoacylation. Proc Natl Acad Sci U S A, 95, 460–465.

60. Auffinger, P. and Westhof, E. (1999) Singly and bifurcated hydrogen-bonded base-pairs in tRNA anticodon hairpins and ribozymes. J Mol Biol, 292, 467–483.

61. James, C.M., Ferguson, T.K., Leykam, J.F. and Krzycki, J.A. (2001) The amber codon in the gene encoding the monomethylamine methyltransferase isolated from Methanosarcina barkeri is translated as a sense codon. J Biol Chem, 276, 34252–34258.

62. Srinivasan, G., James, C.M. and Krzycki, J.A. (2002) Pyrrolysine encoded by UAG in Archaea: charging of a UAG-decoding specialized tRNA. Science, 296, 1459–1462.

63. Hancock, S.M., Uprety, R., Deiters, A. and Chin, J.W. (2010) Expanding the genetic code of yeast for incorporation of diverse unnatural amino acids via a pyrrolysyl-tRNA synthetase/tRNA pair. J Am Chem Soc, 132, 14819–14824.

64. Liang, H., Cavalcanti, A.R. and Landweber, L.F. (2005) Conservation of tandem stop codons in yeasts. Genome Biol, 6, R31.

65. Adachi, M. and Cavalcanti, A.R. (2009) Tandem stop codons in ciliates that reassign stop codons. J Mol Evol, 68, 424–431.

66. Wu, C., Roy, B., He, F., Yan, K. and Jacobson, A. (2020) Poly(A)-Binding Protein Regulates the Efficiency of Translation Termination. Cell Rep, 33, 108399.

67. Ivanov, A., Mikhailova, T., Eliseev, B., Yeramala, L., Sokolova, E., Susorov, D., Shuvalov, A., Schaffitzel, C. and Alkalaeva, E. (2016) PABP enhances release factor recruitment and stop codon recognition during translation termination. Nucleic Acids Res, 44, 7766–7776.

68. Arribere, J.A., Cenik, E.S., Jain, N., Hess, G.T., Lee, C.H., Bassik, M.C. and Fire, A.Z. (2016) Translation readthrough mitigation. Nature, 534, 719–723.

69. Ito-Harashima, S., Kuroha, K., Tatematsu, T. and Inada, T. (2007) Translation of the poly(A) tail plays crucial roles in nonstop mRNA surveillance via translation repression and protein destabilization by proteasome in yeast. Genes Dev, 21, 519–524.

70. Lueck, J.D. (2026) Editing tRNA Genes to Broaden Nonsense Therapeutics. N Engl J Med, 394, 1651–1654.

71. Kim, Y.J., Sivetz, N., Layne, J., Voss, D.M., Yang, L., Zhang, Q. and Krainer, A.R. (2022) Exon-skipping antisense oligonucleotides for cystic fibrosis therapy. Proc Natl Acad Sci U S A, 119.

72. Pena-Rasgado, C., Rodriguez-Manriquez, E., Dundr, M., Bridges, R.J., Hastings, M.L. and Michaels, W.E. (2024) Systematic deletion of symmetrical CFTR exons reveals new therapeutic targets for exon skipping antisense oligonucleotides. NAR Mol Med, 1, ugae017.

73. Ostedgaard, L.S., Zabner, J., Vermeer, D.W., Rokhlina, T., Karp, P.H., Stecenko, A.A., Randak, C. and Welsh, M.J. (2002) CFTR with a partially deleted R domain corrects the cystic fibrosis chloride transport defect in human airway epithelia in vitro and in mouse nasal mucosa in vivo. Proc Natl Acad Sci U S A, 99, 3093–3098.

74. Chwalenia, K., Feng, V.Y., Hemmer, N., Friedrichsen, H.J., Vorobieva, I., Wood, M.J.A. and Roberts, T.C. (2025) AAV microdystrophin gene replacement therapy for Duchenne muscular dystrophy: progress and prospects. Gene Ther, 32, 447–461.

