## Supplemental Figures for "Expanding the ACE-tRNA repertoire across all amino acids and stop codons enables precision and platform therapeutic nonsense suppression"

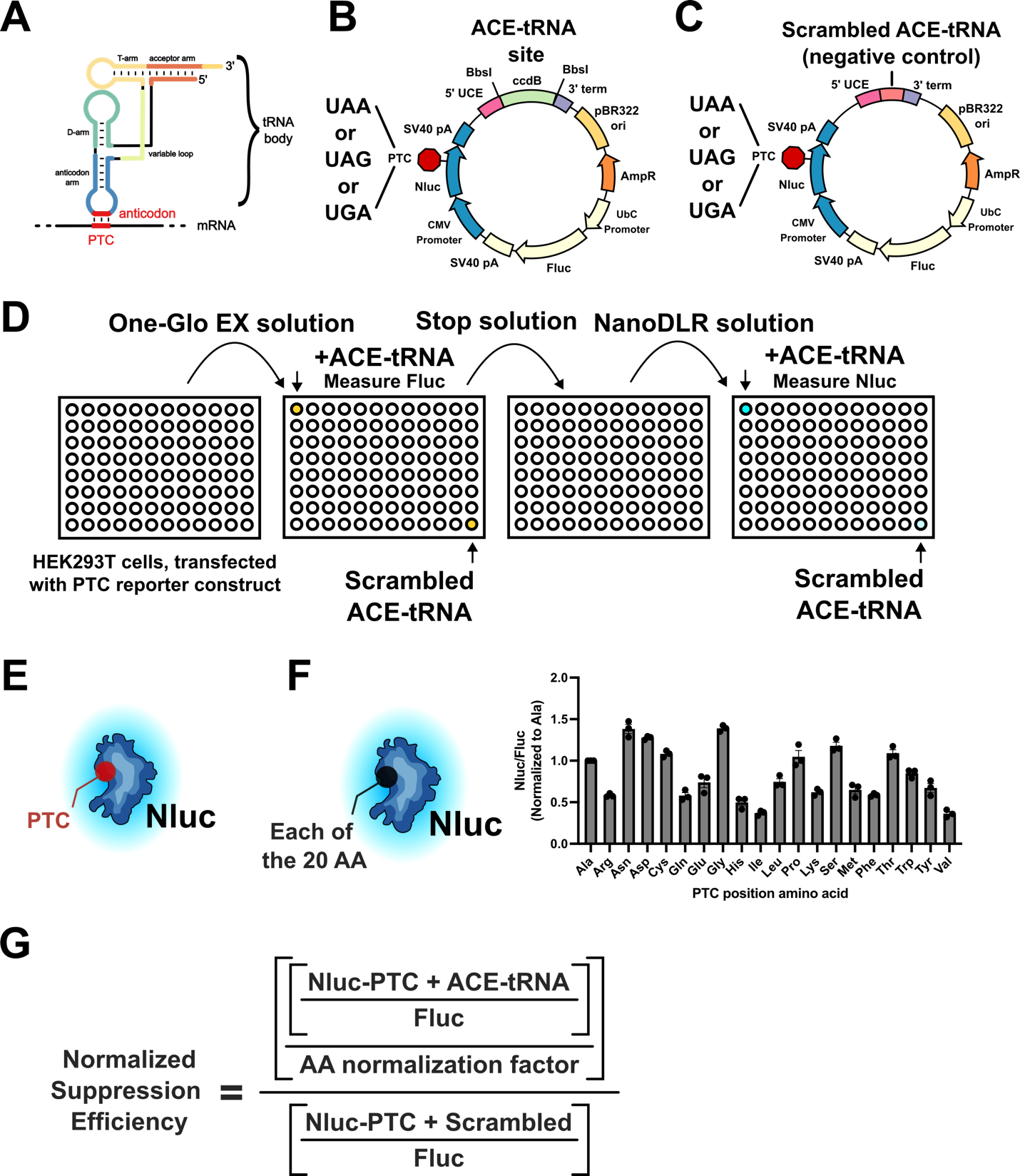

**Supplemental Figure 1**. ACE-tRNA screening methods. (**A**) tRNAs are composed of an anticodon, the nucleotide triplet at the end of the anticodon loop (shown in red), with the rest of the tRNA representing the tRNA ‘body’. ACE-tRNAs, as originally described, maintain the body sequences of the parent tRNA with just the anticodon sequence changed to match the sequence of a PTC (shown in red in the mRNA). (**B**) Three highthroughput cloning and screening vectors were constructed expressing an Nluc-PTC, with the Nluc in each vector containing a unique PTC. A high throughput cloning and expression cassette for ACE-tRNA was included as described previously (Lueck, 2019). An Fluc expression cassette was included as transfection control. (**C**) As a negative control for PTC readthrough, a vector for each PTC had a scrambled non-functional ACE-tRNA cloned in the ACE-tRNA site. (**D**) Following transfection of each ACE-tRNA plasmid in HEK293T cells, the nonsense suppression efficiency for each was determined by dual-luciferase assay (Promega) according to the procedure shown here and as described previously (Porter, 2026). (**E**) The Nluc-PTC reporter had a PTC inserted as described previously (Lueck, 2019). To determine the impact of each amino acid inserted at that position, 20 versions of this vector with each amino acid cloned at this site in Nluc were prepared (**F**), tested as above in HEK293T cells, with the Nluc-AA/Fluc data normalized to Nluc-alanine/Fluc for each amino acid. The data are presented as the average of three separate transfections (N = 3), with the error presented as the S.E.M. (**G**) The normalized suppression efficiency was calculated as per the equation shown here. The AA normalization factor is the data shown in (**F**).

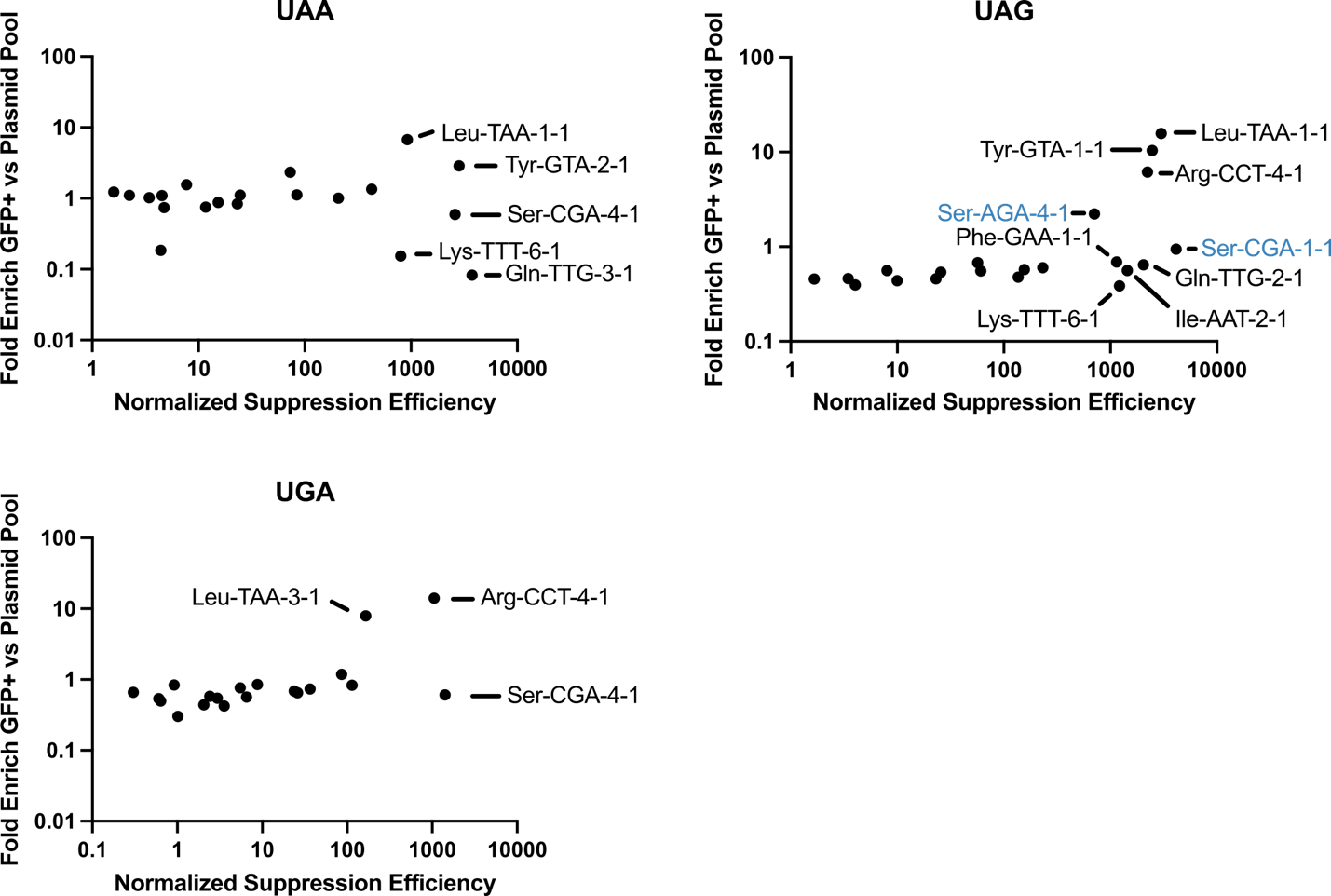

**Supplemental Figure 2.** Comparison of the sup-tRNA screen presented in this work to the prime editing approach presented in Pierce et al. 2025. The x-axis represents the average normalized suppression efficiency of the best-performing ACE-tRNA for each family (taken from data shown in Fig. 1) compared to the average fold enrichment over background in the prime editing screen shown in Pierce et al., 2025. Two different tRNA-Ser families are highlighted (blue text) in the UAG comparison as tRNA-Ser-CGA-1-1 displayed the highest efficiency in the screen presented in this study, while tRNA-Ser-AGA-4-1 displayed the highest efficiency in the prime editing selection shown in Pierce et al., 2025.

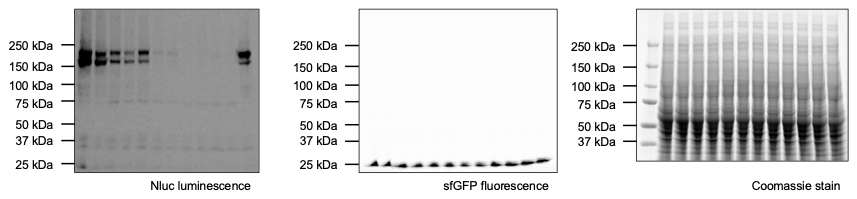

**Supplemental Figure 3.** Whole gel images from Figure 2A.

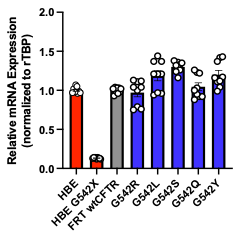

**Supplemental Figure 4.** RT-qPCR analysis of CFTR mRNA transcript abundance in 16HBE14o- (WT CFTR, positive control, red left bar), 16HBEge G542X (CFTR transcript affected by NMD, negative control, red right bar), or FRT cells stably expressing WT (grey bar) or CFTR p.G542 variants (blue bars).

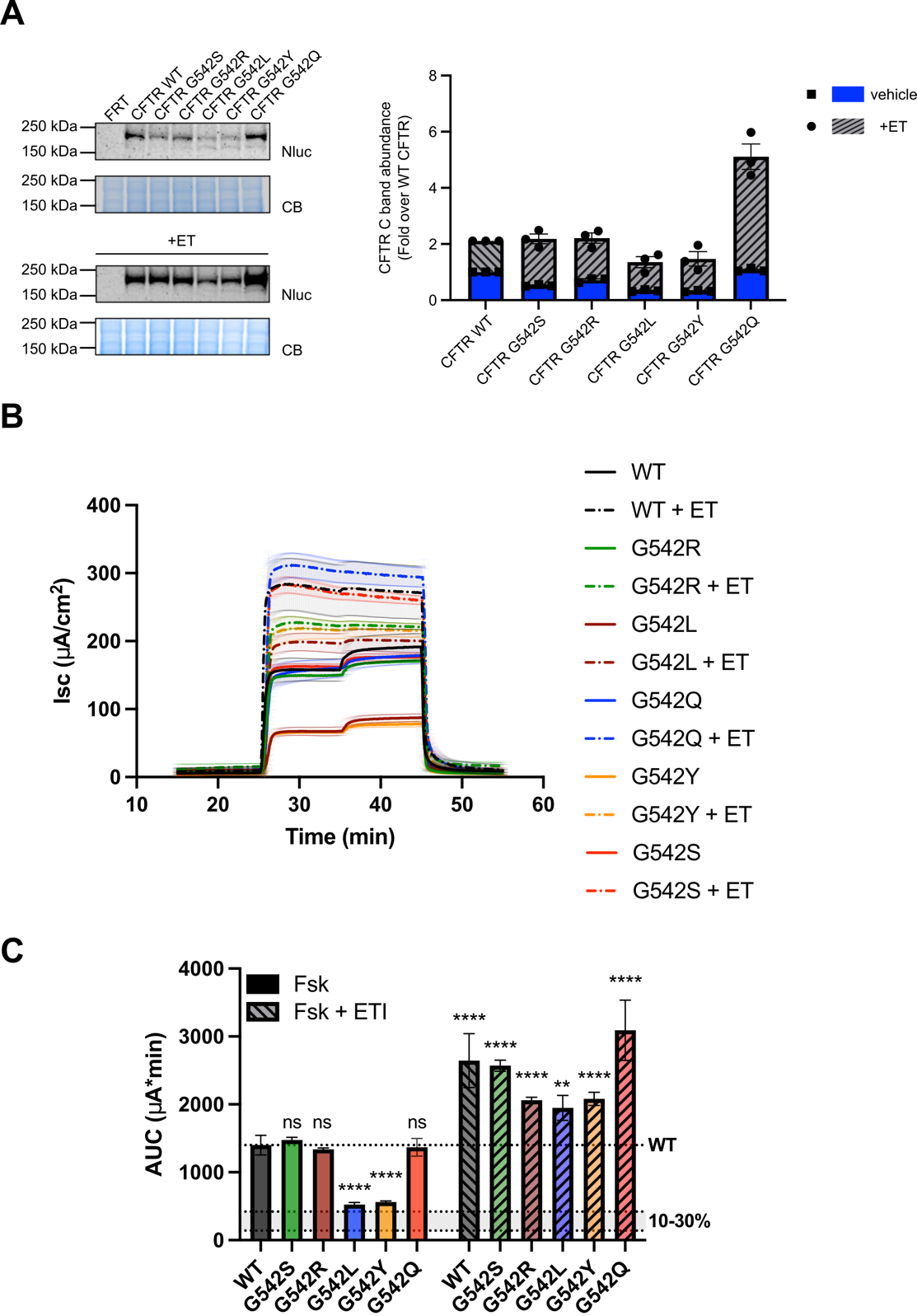

**Supplemental Figure 5.** CFTR p.G542 variants were cloned and FRT cell lines stably expressing these CFTR variants were selected. (**A**) Expression levels of full-length mature CFTR (C-band) p.G542 variants was analyzed by SDS-PAGE and in-gel luminescence band densitometry both without (vehicle, DMSO) and with elexacaftor/tezacaftor (+ET). Total protein was isolated from FRT cells stably expressing CFTR variants. Data presented here are the average of three independent gels (N = 3) with the error bars representing S.E.M. (**B**) CFTR function in the resulting FRT stable lines was measured by short-circuit chloride conductance in Ussing chamber assays, with representative current traces shown both with and without the CFTR modulators elexacaftor (E) and tezacaftor (T). (**C**) Analysis of the current trace area under the curve (A.U.C.) for each condition (N >= 5) was compared to WT CFTR treated with forskolin (Fsk) by two-way ANOVA followed by Dunnett’s multiple comparisons test (Adjusted P value <0.01 (**), <0.0001 (****)).

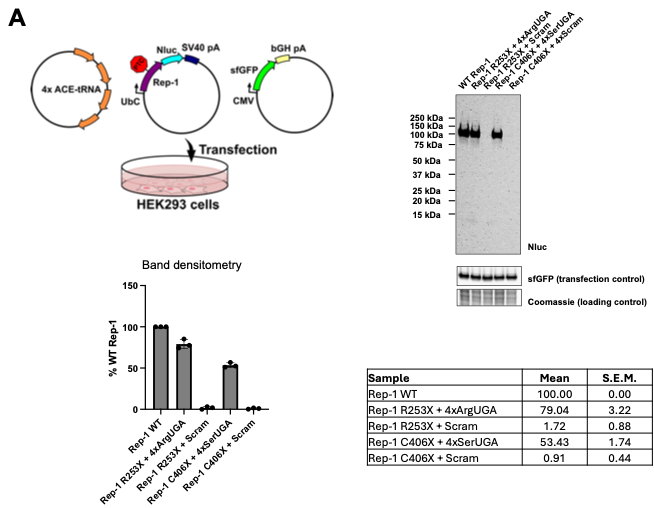

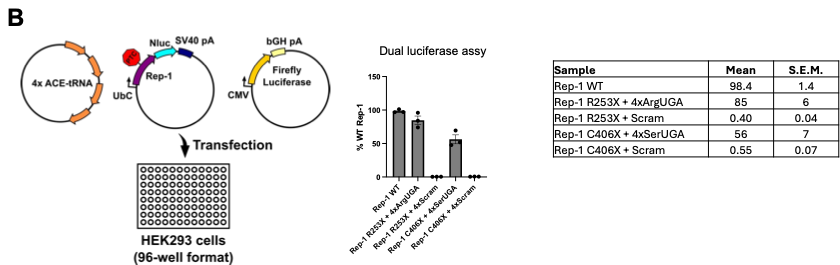

**Supplemental Figure 6.** Comparison of in-gel luminescence and dual luciferase assay as a means of determining rescue of full-length Rep-1 after ACE-tRNA treatment. (**A**) For in-gel luminescence (IGL), HEK293T cells were transfected as per the diagram shown at the left. After 24 hours the cells were scraped in RIPA buffer and equal amounts of protein for each sample were resolved by SDS-PAGE. The gel was subjected to imaging for Nluc luminescence and GFP fluorescence (transfection normalization), with protein amounts quantified by band densitometry. Rescue of full-length p.R253X and p.C406X were compared to WT Rep-1 expression in both cases (% WT). (**B**) For the high-throughput dual luciferase assay, HEK293T cells were transfected as per the diagram at the left. After 24 hours the cells were subjected to dual luciferase assay (Promega), with the Nluc/Fluc luminescence after treatment with ACE-tRNA for each Rep-1-PTC compared to WT Rep-1 (% WT). In all cases the data represent the mean of three independent transfections (N = 3), with the error represented by the S.E.M.

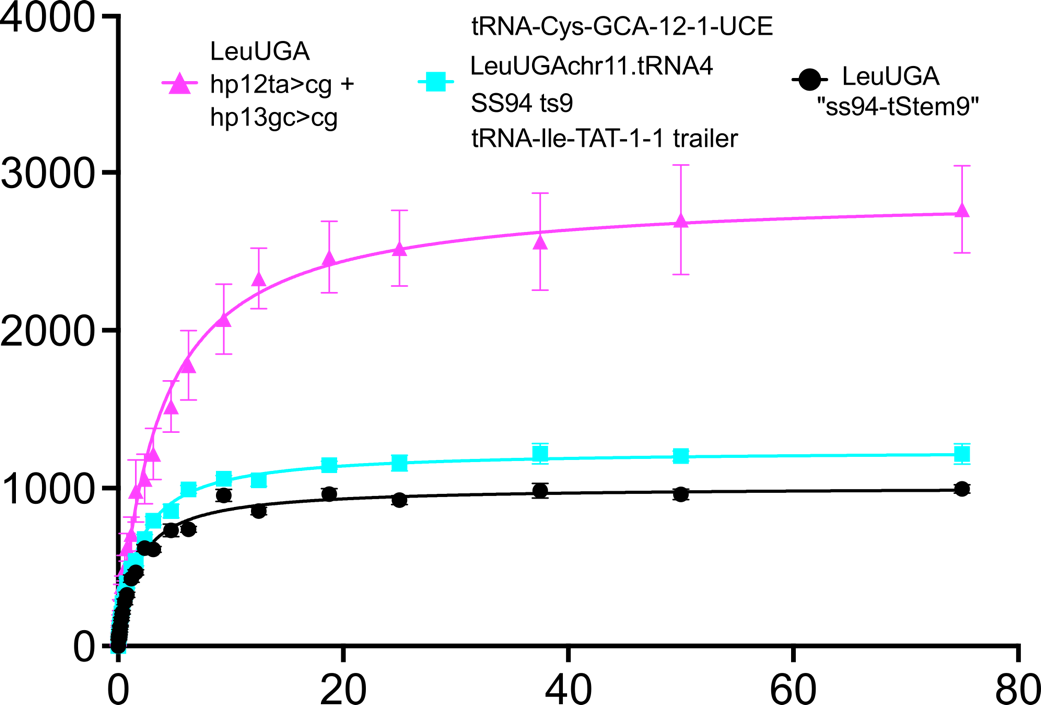

**Supplemental Figure 7.** The DNA-concentration-dependence of Nluc-PTC luminescence of several nonsense suppressor tRNAs is shown here. The sup-tRNAs LeuUGA hp12ta>cg + hp13gc>cg and LeuUGA “ss94-tstem9” sequences were derived from the previous publication (Pierce 2025). The ACE-tRNA “tRNA-Cys-GCA-12-1-UCE-LeuUGAchr11.tRNA4-SS94-ts9-tRNA-Ile-TAT-1-1-trailer” was derived from the previous publication (Porter 2024).

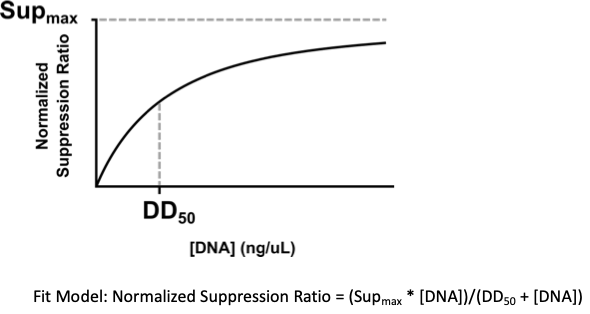

**Supplemental Figure 8.** The DNA-concentration-dependence of Nluc-PTC luminescence of original or optimized ACE-tRNAs following transfection was fit according to the model shown here.

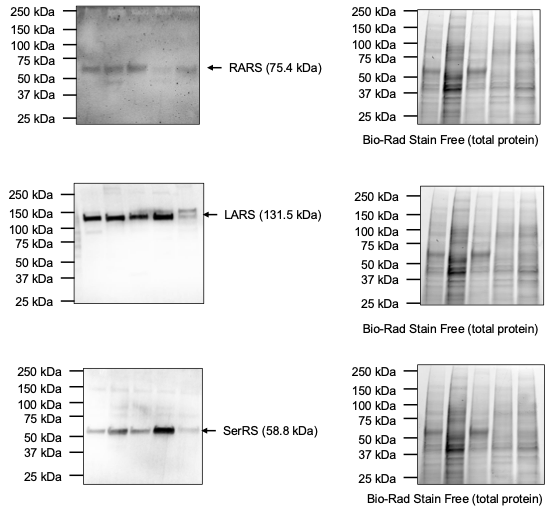

**Supplemental Figure 9.** Full blot and gel images from Figure 5B.

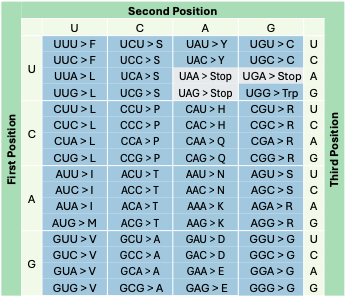

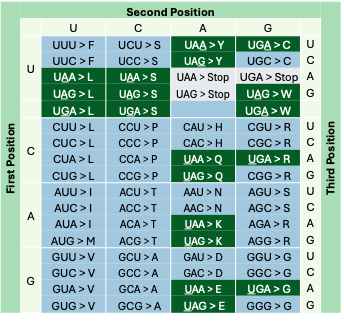

**Supplemental Figure 10.** Standard codon table (Top) and codon table showing all possible PTC-to-ACE-tRNA conversions to rescue a PTC resulting from a single nucleotide substitution (Bottom).

| **Gene** | **PTC context** |
| --- | --- |
| Nluc-UAA | ATC AAC GGA **TAA** GTG ACC GGC |
| Nluc-UAG | ATC AAC GGA **TAG** GTG ACC GGC |
| Nluc-UGA | ATC AAC GGA **TGA** GTG ACC GGC |
| CFTR p.G542X | ATA GTT CTT **TGA** GAA GGT GGA |
| Rep-1 p.W58X | CTA TTG TCC **TAG** CTA AAG GAA |
| Rep-1 p.K234X | TTA GTA TCA **TAG** CTG CTG TAT |
| Rep-1 p.R253X | AAT GTT AGT **TGA** TAT GCA GAG |
| Rep-1 p.R267X | CTT GCA TTT **TGA** GAA GGA CGA |
| Rep-1 p.R293X | GTA GAA AAG **TGA** ATG CTA ATG |
| Rep-1 p.Y308X | TAT GAG AAA **TAG** CCT GAT GAA |
| Rep-1 p.E382X | GGC CAA GGA **TAA** CTC CCC CAG |
| Rep-1 p.C406X | TCA GTA CAG **TGA** CTT GTA GTG |
| Rep-1 p.Q422X | ATT ATA GAT **TAG** TTT GGT CAG |
| Rep-1 p.S453X | AGG CAG ATC **TGA** AGG GCA GTG |

**Table S1**. Nucleotide contexts of PTC reporters and genes used in this study.

|  | ACE-tRNA^Arg^_UGA_ | | OptACE-tRNA^Arg^_UGA_ | |
| --- | --- | --- | --- | --- |
|  | DD_50_ (ng/μL) | Sup_max_ (a.u.) | DD_50_ (ng/μL) | Sup_max_ (a.u.) |
| HEK293T | 7.3 ± 0.8 | 5000 ± 150 | 5 ± 0.5 | 6900 ± 190 |
| 16HBE14o- | 4.3 ± 0.4 | 1500 ± 40 | 1.55 ± 0.13 | 1640 ± 30 |
| HepG2 | 5.2 ± 0.7 | 3900 ± 150 | 2.2 ± 0.3 | 4000 ± 150 |
| HeLa | 7.4 ± 1.2 | 1700 ± 80 | 8.3 ± 1.2 | 1870 ± 90 |
| FRT | 9.5 ± 2.7 | 210 ± 20 | 6.1 ± 1.1 | 300 ± 15 |

|  | ACE-tRNA^Leu^_UGA_ | | OptACE-tRNA^Leu^_UGA_ | |
| --- | --- | --- | --- | --- |
|  | DD_50_ (ng/μL) | Sup_max_ (a.u.) | DD_50_ (ng/μL) | Sup_max_ (a.u.) |
| HEK293T | 4.5 ± 0.5 | 1600 ± 50 | 1.14 ± 0.14 | 1620 ± 40 |
| 16HBE14o- | 6.9 ± 0.8 | 250 ± 10 | 0.89 ± 0.08 | 760 ± 15 |
| HepG2 | 2.0 ± 0.3 | 1480 ± 60 | 0.98 ± 0.12 | 1860 ± 50 |
| HeLa | 4.4 ± 0.6 | 930 ± 35 | 1.4 ± 0.2 | 1280 ± 40 |
| FRT | 10.5 ± 3.2 | 190 ± 20 | 2.4 ± 0.4 | 270 ± 12 |

|  | ACE-tRNA^Ser^_UGA_ | | OptACE-tRNA^Ser^_UGA_ | |
| --- | --- | --- | --- | --- |
|  | DD_50_ (ng/μL) | Sup_max_ (a.u.) | DD_50_ (ng/μL) | Sup_max_ (a.u.) |
| HEK293T | 15.5 ± 1.4 | 5800 ± 200 | 1.51 ± 0.15 | 5600 ± 130 |
| 16HBE14o- | 4.6 ± 0.5 | 1960 ± 55 | 1.11 ± 0.11 | 2200 ± 50 |
| HepG2 | 3.6 ± 0.6 | 2900 ± 140 | 0.71 ± 0.13 | 4000 ± 150 |
| HeLa | 8.3 ± 0.9 | 1160 ± 40 | 2.6 ± 0.3 | 2100 ± 60 |
| FRT | 7.2 ± 0.9 | 1010 ± 40 | 1.7 ± 0.2 | 1280 ± 35 |

**Table S2**. Fits of data shown in Figure 5A. The data were fit according to the nonlinear fit hyperbola (X is concentration) model in GraphPad Prism 11.0.1, with values shown as per the equation in Figure S8. The data presented here are the average of six independent experiments with the error representing the 95% C.I.
